# Effect of Constraints on the Fluctuations and Interactions of Residues in the Gaussian Network Model

**DOI:** 10.64898/2026.12.01.770585

**Authors:** Fatma Senguler Ciftci, Burak Erman

## Abstract

The Gaussian network model (GNM) gives every contact within a cutoff distance the same spring constant. It therefore treats all neighbors of a residue as equivalent, covalent-like springs. The constrained-junction theory of rubber elasticity separates covalent connectivity from steric constraints that restrict the fluctuations of a junction. We bring this distinction into the GNM at the level of the first coordination shell of a residue. We keep the GNM cutoff and give each contact a weight that decays exponentially with the Cα-Cα distance. The probability that a contact belongs to a random spanning tree of the shell splits the contact into a covalent-like share and a steric share. The ratio of the two shares classifies each neighbor as covalent-like or steric. The Schur complement embeds the shell in the whole protein without approximation. Against molecular dynamics simulations of KRAS, ubiquitin and lysozyme, the exponential decay model reproduces the correlations between residues of the same first coordination shell with Pearson coefficients of 0.62-0.70. The GNM gives 0.35-0.50. With exponential weights, the inclusion probability of a contact decreases with the distance between the contacting residues. With uniform weights, it does not. The two weights give the same minimum-cost communication path for only 10-13% of residue pairs. The rest of the protein can only lower effective distance within a first coordination shell. This reduction varies strongly from residue to residue depending on local structural packing, as shown here for KRAS.

## 1. Introduction

In the Gaussian network model (GNM), a folded protein is represented as a coarse-grained network of *N* nodes whose equilibrium thermal fluctuations are governed by the graph Laplacian (Kirchhoff) matrix Γ and its Moore-Penrose pseudoinverse Γ^+^ [1, 2]. While conventional GNM successfully captures global collective motions and crystallographic *B*-factors, it treats all pairwise contacts within a spatial cutoff radius as uniform, topologically equivalent binary edges. Because every neighbor contributes identically, conventional GNM cannot differentiate covalent-like interactions from steric constraints.

The GNM was originally motivated by the statistical thermodynamics of random polymer networks and rubber elasticity [1-3]. Extending this lineage, a rigorous physical framework for separating covalent-like connectivity from steric confinement already exists in the constrained-junction theory of polymer elasticity [3-7]. In classical polymer networks, multiple covalent chains meet at a multi-functional junction to establish permanent topological connectivity, while surrounding entanglements and excluded-volume interactions, termed steric constraints by Flory and Erman, confine junction fluctuations without altering network connectivity [5-7]. In a folded protein, however, a given residue possesses only two true covalent bonds, each along the primary polypeptide chain. Tertiary elasticity therefore relies on strong noncovalent interactions, such as hydrogen bonds, salt bridges, and tight hydrophobic contacts, that are weaker than covalent bonds yet act as covalent-like springs, actively operating on the fluctuations of the residue from its equilibrium position and stabilizing the global fold. Simultaneously, the residue is surrounded by weaker, densely packed spatial neighbors that act as steric constraints: when the residue attempts to fluctuate away from its equilibrium position, these excluded-volume interactions oppose the displacement. Although this steric caging generates an effective restoring force that mimics a harmonic spring in equilibrium fluctuation models, its physical origin is fundamentally different. Rather than forming two sharply demarcated categories, covalent-like and steric interactions span a continuous spectrum of constraint strength: as interaction strength decreases, a neighbor’s role shifts smoothly from providing primary elastic restoring stiffness across collective, low-frequency modes to imposing localized caging that restricts high-frequency, small-amplitude fluctuations.

In a folded protein, both mechanisms operate directly within the first coordination shell of each residue (typically comprising *k*_*i*_ ≈ 8–14 neighbors): (i) Covalent-like constraints: The two bonded chain neighbors ( *j* = *i* ±1 ) provide permanent topological connectivity, while strongly coupled noncovalent neighbors contribute similarly to the mechanical integrity of the local network, and (ii) Steric constraints: Weakly coupled, redundant spatial neighbors form a confining local cage around the central residue without being individually essential to network connectivity. Here, redundant is used in the graph-theoretic sense: such neighbors are already linked to the central residue through alternative paths in the local network, so removing the contact with any one of them leaves the shell connected.

We retain the conventional GNM contact topology defined by a spatial cutoff radius *r*_*c*_, isolate the first coordination shell of a residue, and replace uniform binary unit weights with continuous distance-dependent weights *w*_*ij*_ = exp(−*d*_*ij*_ / *σ* ) [8] for pairs within *r*_*c*_ ( *w*_*ij*_ = 0 outside *r*_*c*_ ) where *d*_*ij*_ is the distance between the Cα atoms of residues *i* and *j*, and *σ* is a decay length, so that contacts carry stiffnesses proportional to their physical proximity [9-12]. Using the Matrix-Tree Theorem [13, 14] and Foster’s identity [15], we partition each contact’s mechanical role into complementary covalent-like and steric shares, derive exact spectral and entropic signatures of single-contact removal, and introduce a per-residue steric-to-covalent-like ratio ( *ρ*_*i*_ ) and a shell-level ratio analogous to the junction-constraint parameter *κ* of the constrained-junction theory [4, 5, 7]. In that theory, *κ* measures how strongly the surrounding chains restrict the fluctuations of a junction; *κ* = 0 gives the phantom network and *κ* → *∞* the affine network. Finally, we employ Schur-Kron reduction [16] to (i) embed the isolated shell into the surrounding protein, to separate direct contacts between shell residues from the coupling that the rest of the protein adds between the same residues, and (ii) project external perturbations, such as ligand binding, partner association, or distal mutations, onto a fixed-size local operator for direct comparison (Section S8.2 gives an example).

We test the model against molecular dynamics (MD) simulations of KRAS, ubiquitin and lysozyme. We then compare how the GNM and the exponential decay model distribute inclusion probabilities among contacts, and how they change the minimum-cost paths of allosteric communication, in these proteins and in CheY. Sections, tables and figures numbered with the prefix S are in the Supplementary Material.

## 2. Theory

### 2.1 Physical Postulates and Uniqueness of the Exponential Weight Function

In the conventional GNM, all pairwise contacts within a geometric cutoff radius *r*_*c*_ are assigned uniform unit weights ( *w*_*jk*_ = 1), treating every neighbor in the first coordination shell as mechanically identical regardless of spatial separation. To resolve the continuous spectrum between strong covalent-like anchors and weak steric constraints, the pairwise coupling stiffness *w*(*r*) at separation *r* ∈ (0, *r*_*c*_ ] must reflect the underlying statistical mechanics of the interactions. We propose four plausible postulates for the weight function *w*(*r*) :

1. **Positivity and Normalization:** To guarantee mechanical stability (positive semidefiniteness of the network Kirchhoff matrix) and fix the overall stiffness scale at zero separation, *w*(*r*) > 0 with *w*(0) = 1 .
2. **Strict Monotonic Decay (** *dw* / *dr* < 0 ): The effective spring constant *w*(*r* ) = ∂^2^*F* / ∂*r*^2^ is the curvature of the potential of mean force 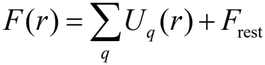along the inter-residue coordinate, summed over all active direct interaction types *q* (covalent, hydrogen-bond, salt-bridge, hydrophobic, and van der Waals) together with the free-energy contribution *F*_rest_ (*r* ) of the surrounding protein matrix and solvent. Because each physical interaction *U*_*q*_ is a confining well that is stiffest at its equilibrium minimum and softens with increasing separation, and because the minima of distinct interaction types occur at different distances across the first coordination shell, at least one contribution is off its minimum at every *r* ∈(0, *r*_*c*_ ], requiring *dw* / *dr* < 0 .
3. **Spatial Memorylessness:** The relative attenuation of coupling stiffness across an additional spatial increment Δ*r* depends only on the increment itself and not on the baseline separation *r*, yielding the multiplicative Cauchy functional equation:

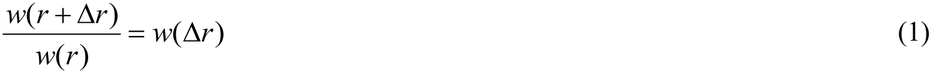
4. **Smoothness and Characteristic Decay Length:** The interaction possesses a finite, smooth characteristic decay length *σ* > 0, such that *w*(*r*) is right-differentiable at the origin with initial attenuation rate 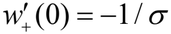.

#### Exclusion of Constant Weights and Uniqueness of Exponential Decay

Even before invoking spatial memorylessness, Postulate 2 immediately rules out uniform step-function weight of conventional GNM within the first coordination shell: a constant weight *w*(*r*) = 1 for 0 < *r* ≤ *r*_*c*_ yields *dw* / *dr* = 0 (corresponding to an unphysical infinite decay length *σ* → ∞ in Postulate 4), erasing the mechanical distinction between short, stiff anchors and distant steric neighbors. Furthermore, while alternative weight functions such as Gaussian (*w*(*r*) = exp(−(*r* / *σ* )^2^)) [8, 17] or power-law decays [18] satisfy monotonicity, they violate Postulate 3 because their fractional attenuation depends explicitly on *r*. As shown in Appendix A, imposing Postulates 1-4 uniquely determines the continuous functional form of the edge weight within the cutoff radius as the single exponential decay:

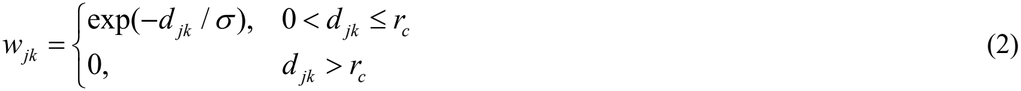

where *d*_*jk*_ is the *C*^*α*^--*C*^*α*^ distance between residues *j* and *k*. Here, *r*_*c*_ defines both the first coordination shell of *i* and the interaction cutoff between any pair of residues (*j, k*) in the network, so the model reduces identically to conventional GNM except that non-zero off-diagonal couplings take the distance-dependent values −*w*_*jk*_ = −exp(−*d* _*jk*_ / *σ*) rather than −1. Section S5 compares this weight with couplings derived from the MD trajectories of KRAS and adenylate kinase, and Section S11 compares it with Gaussian and power-law weights.

### 2.2 First Coordination Shell Definition and Intra-Shell Kirchhoff Matrix

For a central residue *i*, we define its first coordination shell *S*_*i*_ and the augmented local node set 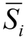 using the cutoff radius *r*_*c*_ :

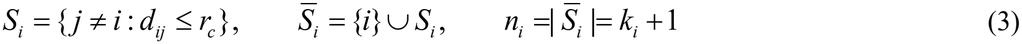

where *n*_*i*_ is the number of residues in the augmented local set. Because peripheral neighbors in *S*_*i*_ can be separated by up to 2*r*_*c*_, only the subset of intra-shell pairs satisfying *d* _*jk*_ ≤ *r*_*c*_ form active edges 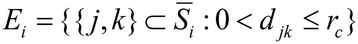 with 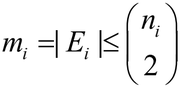 contacts. Assuming 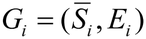 is connected, its cycle rank, the number of independent cycles in the shell, is:

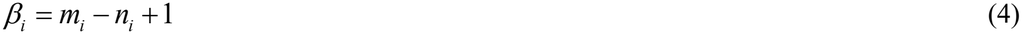

Using the exponential weights *w*_*jk*_ from Eq. (2), the isolated intra-shell Kirchhoff matrix Γ^(*i*)^ has entries:

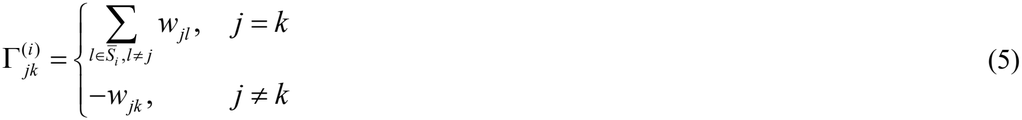

### 2.3 Intra-Shell Spanning Trees and Foster’s Identity

By Kirchhoff’s Matrix-Tree Theorem [13, 14], the weighted spanning-tree partition function *Z*_*i*_ of the shell is given by the product of the *n*_*i*_ −1 non-zero eigenvalues 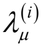 of Γ^(*i*)^ (the remaining eigenvalue, 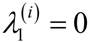, belongs to the uniform translation of the shell) divided by *n*_*i*_:

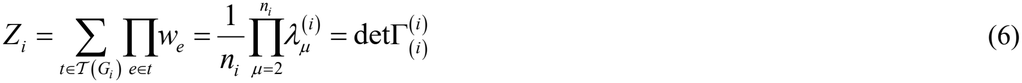

where *T* (*G*_*i*_) is the set of all spanning trees *t* of *G*_*i*_, *w*_*e*_ is the weight of contact *e*, and 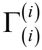 is the grounded minor obtained by deleting the row and column of the central residue *i*.

For any active intra-shell edge *e* = (*j, k*)∈ *E*_*i*_, the probability *p* _*jk*_ that a spanning tree, sampled with probability proportional to the product of its contact weights, contains edge (*j, k*) is given by the Burton-Pemantle theorem [14, 19]:

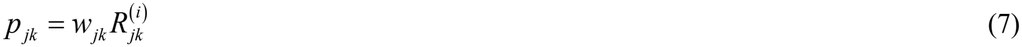

where 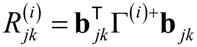 is the effective distance across edge (*j, k*) in the shell [20, 21], Γ^(*i*)+^ is the Moore-Penrose pseudoinverse, and **b** _*jk*_ is the edge incidence vector, with +1 at *j*, −1 at *k* and zero elsewhere.

Because every active contact *e* = (*j, k*)∈ *E*_*i*_ has 0 < *p* _*jk*_ ≤ 1, its contribution splits into a covalent-like (connectivity) share *c* _*jk*_ = *p* _*jk*_ and a complementary steric constraint share *s* _*jk*_ = 1− *p* _*jk*_. Summing over all *m*_*i*_ = |*E*_*i*_| active intra-shell edges yields Foster’s identity [15]:

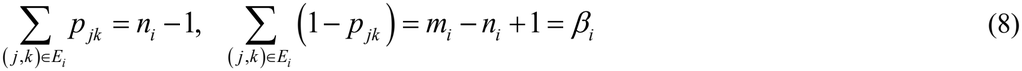

The total covalent-like share equals the *n*_*i*_ −1 edges required to span the shell, whereas the total steric share equals the cycle rank *β*_*i*_ of the redundant constraints. Section S10.1 derives Eq. (8). Section S1.5 checks Eqs. (7) and (8) numerically.

### 2.4 Spectral and Entropic Signatures of Contact Removal

Deleting an active intra-shell contact *e* = (*j, k*)∈ *E*_*i*_ perturbs the shell Kirchhoff matrix by a rank-one modification, 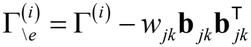 Applying the trace identity and the matrix determinant lemma on the subspace orthogonal to the constant translation mode gives:

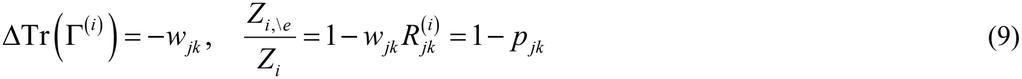

Thus, removing any contact of weight *w*_*jk*_ reduces the total spectral stiffness (trace) by exactly 2 *w*_*jk*_ regardless of its location. However, the fractional collapse in the spanning-tree partition function equals *p* _*jk*_. Expanding *p* _*jk*_ in the orthonormal eigenbasis {**u**_*μ*_ } of Γ^(*i*)^ shows how this loss is distributed across normal modes:

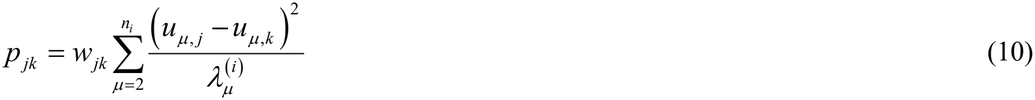

At fixed weights and temperature, modeling the shell as a three-dimensional harmonic network yields the exact change in configurational entropy 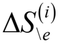 upon removing contact *e* = (*j, k*) :

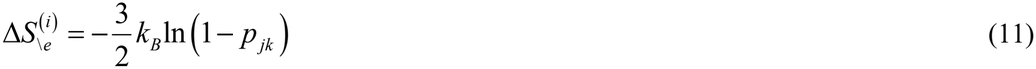

Here *k*_*B*_ is the Boltzmann constant. Contacts with small *p* _*jk*_ produce minimal entropic change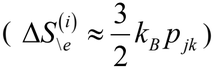, acting as replaceable steric constraints. Conversely, contacts with large *p* _*jk*_ induce substantial configurational softening upon removal, identifying essential covalent-like anchors.Section S10.2 derives Eqs. (9) and (11).

Appendix B gives the first-order change of the Fiedler value and vector when a contact is removed.

### 2.5 Covalent-like vs. steric classification: per-edge ratio and per-residue summary

The inclusion probability 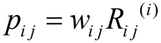of Section 2.3 measures the fraction of the edge’s own fluctuation that survives when the rest of the shell is present (Section 2.7). It therefore admits a direct physical reading: when *p*_*i j*_ → 1, the edge is the only route between i and j and behaves as a free spring; when *p*_*i j*_ → 0, its length is fixed by parallel paths and it acts as a constraint. Splitting each contact’s role into a covalent-like share and a steric share,

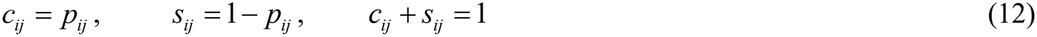

and forming their ratio gives the per-edge steric-to-covalent-like ratio

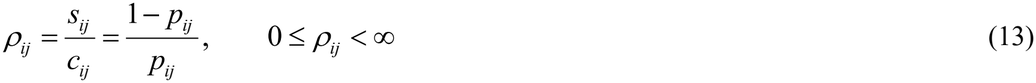

Because the map *p*_*i j*_ ↦ *ρ*_*i j*_ is strictly decreasing, a threshold on *ρ*_*i j*_ is equivalent to a threshold on *p*_*ij*_, and hence on the stiffness comparison 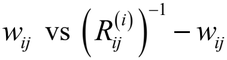 between the direct edge and the combined stiffness of all alternative intra-shell pathways. The ratio form is convenient because it separates the two classes on a scale on which unity marks equal shares: *ρ*_*i j*_ < *ρ*^*^ classifies neighbor j as covalent-like relative to i, and *ρ*_*ij*_ ≥ *ρ* * classifies it as steric. The strict structural threshold is *ρ*\* = 1, which corresponds exactly to 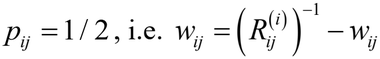 : the edge is covalent-like precisely when its direct coupling stiffness exceeds the combined stiffness of all alternative parallel pathways in the shell. We refer to this as the strict threshold.

In practice, a strict threshold of ρ* = 1 is too restrictive for first coordination shells with *k*_*i*_ ≈ 8-14 neighbors, where most edges are redundant by construction and *p*_*ij*_ therefore rarely exceeds 1/2. We accordingly adopt the operational threshold

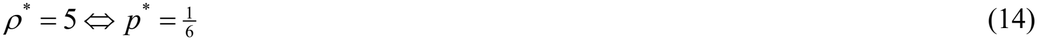

and classify neighbor j as covalent-like if ρ_ij_ < 5, steric if ρ_ij_ ≥ 5. The value 5 is not a consequence of the Kirchhoff/Foster/spanning-tree formalism; it is a physically motivated operational threshold whose justification is geometric and is described below. The strict threshold ρ* = 1 is retained as the limiting case in which the direct edge dominates its alternatives.

Geometric justification of *ρ*\* = 5: The exponential weight *w*_*ij*_ = exp(−*d*_*ij*_ / *σ*) with σ = 1.5 Å, (fixed from crystallographic B-factors; Sections S1.2 and S6) together with the cutoff r_c_ = 7.8 Å, assigns a steeply distance-dependent stiffness to each edge (Table 1). In the Cα coarse-grained representation the three principal interaction classes of a folded protein occupy distinct, well-separated Cα-Cα distance regimes:

**Table 1.** Interaction classes and their characteristic Cα-Cα separations in the exponential decay model.

| Cα-Cα distance *d<sub>ij</sub>* | Interaction class | *w<sub>ij</sub>* = exp(−*d* / 1.5) |
|---|---|---|
| ≈ 3.8 Å | covalent (sequence-adjacent, \|i − j\| = 1) | 0.079 |
| ≈ 4.5-6.5 Å | hydrogen bond, salt bridge, tight hydrophobic | 0.050-0.013 |
| ≈ 7-7.8 Å | weak steric packing (cage) | 0.0094-0.0055 |

The covalent Cα-Cα separation is fixed by polypeptide geometry at ≈ 3.8 Å (the virtual-bond length of a trans peptide). Hydrogen-bonded and salt-bridged residue pairs occupy a Cα-Cα separation of roughly 4.5-6.5 Å (e.g. β-sheet H-bonded pairs at ≈ 4.8-5.5 Å, α-helical i, i+4 pairs at ≈ 6.2 Å, side-chain H-bonds and salt bridges in the 5-7 Å range). Contacts beyond ≈ 7 Å cannot support a backbone H-bond or a salt bridge and act mainly as steric neighbors. The exponential weight places a steep decrease, by a factor of about 4, in *w*_*ij*_ between the covalent length (3.8 Å) and the H-bond-compatible regime (≈ 6 Å), and a further factor of ≈ 3 between ≈ 6 Å and *r*_*c*_ = 7.8 Å.

Because the effective distance 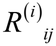 is of comparable magnitude for all edges of a dense shell, the distance dependence of *ρ*_*ij*_ is dominated by 1 / *w*_*ij*_ = exp(*d*_*ij*_ / *σ*). The operational threshold ρ* = 5 therefore corresponds to the H-bond-compatible regime and contacts in this regime are classified covalent-like, while contacts longer than this are steric. This gives ρ* = 5 a physical rather than an arbitrary meaning.

However, two points should be stated explicitly. First, the mapping from *ρ*_*ij*_ to *d*_*ij*_ is not one-to-one. Because of the 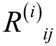 factor, two edges at the same *d*_*ij*_ in different shells may have different *ρ*_*ij*_, and vice versa. The correspondence “ρ* = 5 ↔ d ≈ 6.5-7 Å” is therefore approximate and refers to the typical behavior of dense shells, not to a strict per-edge identity. Second, the numerical correspondence between ρ* and d depends on the weight parameters σ and r_c_. The value ρ* = 5 is meaningful within the choice σ = 1.5 Å, r_c_ = 7.8 Å used throughout this work; a different weight function or cutoff would shift the mapping and would require a corresponding recalibration. Table S15 of the Supplementary Material repeats the classification for ρ* = 3, 4, 5, 6 and 8. The fraction of covalent-like contacts depends on ρ*. With exponential weights it rises from 41% to 91% in KRAS. Two results hold at every value. The chain neighbors are covalent-like. Covalent-like non-bonded contacts are about 1 Å shorter than steric ones. We emphasize that ρ* = 5 is an operational threshold, not a derived one; the only value of *ρ*_*ij*_ singled out by the theory itself is *ρ*_*ij*_ = 1 (Eq. 13).

Summing the per-edge shares over the k_i_ contacts incident to the central residue i yields the local covalent-like and steric coordination shares

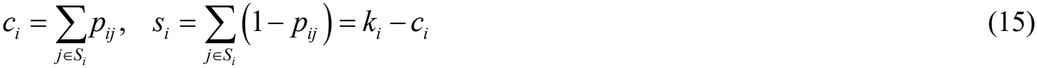

and the per-residue steric-to-covalent-like ratio

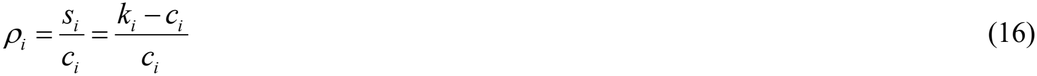

Here ρ_i_ < 1 indicates that residue i’s incident coordination is on average covalent-like, and ρ_i_ > 1 that it is on average sterically caged. We stress that ρ_i_ is a per-residue summary: it averages over the k_i_ neighbors of i and therefore does not classify individual neighbors. The per-neighbor classification is given by ρ_ij_ (Eq. 13), and it is ρ_ij_ that should be used whenever the question is which of i’s neighbors are covalent-like and which are steric. The per-residue ρ_i_ is a coarse-grained descriptor of the mechanical character of residue i’s local environment and is reported as such.

Finally, we note that the shell-level analogue of the constrained-junction parameter κ of the constrained-junction theory is obtained by summing the shares over all intra-shell edges, not only those incident to i. By Foster’s identity (Eq. 8) the total covalent-like share over E_i_ equals n_i_ − 1 and the total steric share equals the cycle rank β_i_ = m_i_ − n_i_ + 1, so that the shell-level ratio

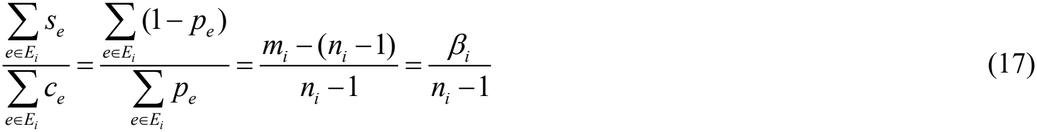

is the combinatorial analogue of the κ parameter of the constrained-junction theory.

Under uniform GNM weights, p_ij_ reduces to the purely topological effective distance 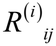, so ρ_ij_ is governed entirely by the shell’s connectivity and carries no information about the physical strength of the contact. In the shells examined here, ρ_ij_ decreases with d_ij_ under GNM weights (Section 3.4): peripheral neighbors acquire larger p_ij_ and are therefore classified as more covalent-like than close ones. This is a topological artifact of the uniform weight and is physically wrong; a contact near the cutoff is rarely a covalent-like anchor. Under the exponential weight, the steep distance decay of *w*_*ij*_ = exp(−*d*_*ij*_ / *σ*) dominates any variation of 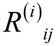 across the shell, reversing the trend: ρ_ij_ now increases with d_ij_, so that close contacts are classified as covalent-like and peripheral ones as steric. This is the expected behavior, and it is what motivates the operational threshold ρ* = 5, which separates the close, H-bond-compatible contacts (ρ_ij_ < 5) from the far, steric ones (ρ_ij_ ≥ 5). The uniform GNM weights cannot produce this separation.

### 2.6 Embedding the Shell in the Full Protein via Schur-Kron Reduction

An isolated shell Γ^(*i*)^ neglects indirect mechanical pathways that exit 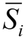, traverse the surrounding tertiary fold 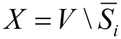 (*V* is the set of all *N* residues), and re-enter the shell. Partitioning the full protein Kirchhoff matrix Γ (constructed using the same cutoff-confined exponential weights *w*_*jk*_ = exp(−*d* _*jk*_ / *σ*) for *d* _*jk*_ ≤ *r*_*c*_ and *w*_*jk*_ = 0 for *d* _*jk*_ > *r*_*c*_) into blocks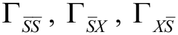, and Γ _*XX*_, and eliminating environmental degrees of freedom under mechanical equilibrium (**f**_*X*_ = 0, i.e. no external force acts on the residues of *X*) yields the environment-embedded effective shell Kirchhoff matrix via Schur-Kron reduction [16, 22]:

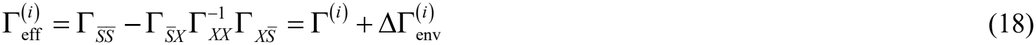

Three exact properties govern this reduction:

1. **Environmental stiffening:** Because Γ _*XX*_ is a nonsingular *M* -matrix (an invertible matrix with non-positive off-diagonal elements and a non-negative inverse) and off-diagonal blocks are non-positive, the environmental feedback operator 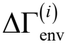 adds non-negative effective stiffness 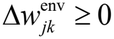to every intra-shell pair—including indirect effective couplings between peripheral shell neighbors separated by *d* _*jk*_ > *r*_*c*_ whose direct weight *w*_*jk*_ = 0 .
2. **Preservation of effective distances:** Elimination commutes with grounding, so the effective distance 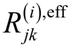 computed from 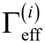 equals the exact effective distance *R*_*jk*_ in the full protein [23].
3. **Exact free-energy and entropy factorization:** Evaluating the pseudodeterminants (det^*^ denotes the product of the non-zero eigenvalues) across the Schur partition yields:

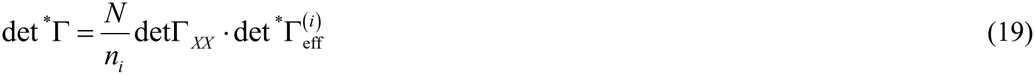

Taking logarithms shows that an isolated shell omits both the background scaffold entropy lndetΓ _*XX*_ and the environmental stiffening contribution inside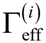. Section S10.3 derives Eq. (19).

### 2.7 Fluctuations, Effective Distance and Inclusion Probability

The weights of Eq. (2) fix the potential energy of the network. Let Δx _*j*_ be the fluctuation of the Cα atom of residue *j* from its equilibrium position. Let *γ* be a uniform force constant, so that the spring constant of contact (*j, k*) is *γ w*_*jk*_. The potential energy of the protein is [1, 2]

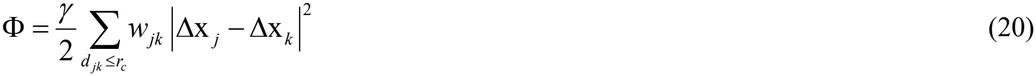

The sum runs over all pairs of residues with *d* _*jk*_ ≤ *r*_*c*_. The probability of a fluctuation is proportional to exp(−Φ / *k*_*B*_*T*), where *k*_*B*_ is the Boltzmann constant and *T* is the absolute temperature. This distribution is Gaussian. Its second moments are [1, 2, 24]

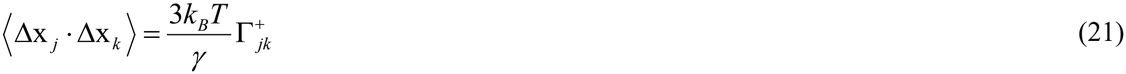

where Γ^+^ is the pseudoinverse of the Kirchhoff matrix Γ of the whole protein. The normalized correlation of the fluctuations of *j* and *k* is

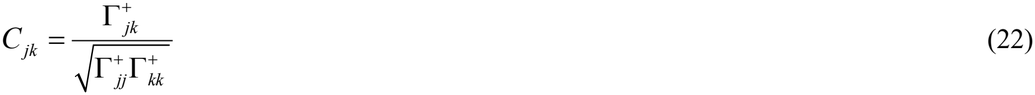

The distance between *j* and *k* fluctuates with the separation vector Δx _*j*_ − Δx_*k*_. From Eq. (21),

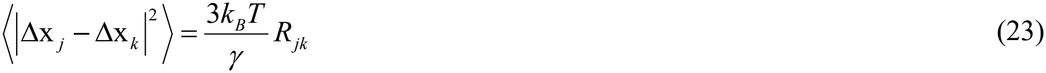

where 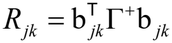 is the effective distance between *j* and *k* in the whole protein. The fluctuations are the same in every direction. (Section S3.3 tests this in MD). To first order, the change Δ*d* _*jk*_ of the distance between *j* and *k* is the component of the separation vector along the line joining *j* and *k*. One third of the mean-square fluctuation lies along this line:

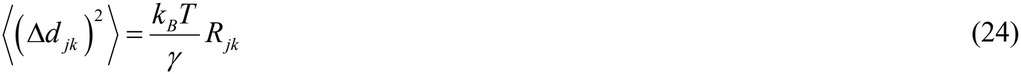

The pair compliance is *R*_*jk*_ / *γ* (Appendix D). For a direct contact in the full protein, Eq. (7) gives *p* _*jk*_ = *w*_*jk*_ *R*_*jk*_. Equation (24) then gives

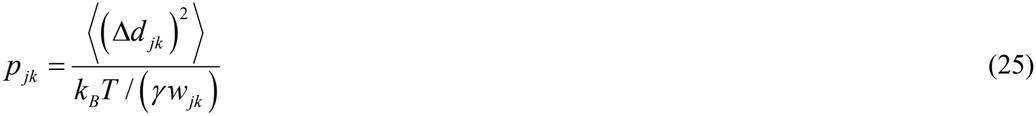

The denominator is the distance variance of the isolated spring. A value of *p* _*jk*_ near one gives nearly the isolated-spring variance. A small value indicates strong relative suppression by the other paths. Section 3.1 compares the correlations in Eq. (22) with molecular dynamics. For an isolated shell, use 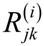 in place of *R*_*jk*_. In the embedded shell, Eq. (24) gives the full-protein variance. Use the direct weight for the original contact and the total reduced weight for the effective edge. Section S10.4 derives Eqs. (23) and (24).

## 3. Results

### 3.1 Correlations in the first coordination shell. Comparison of the GNM and the exponential decay model with molecular dynamics simulations

Both models predict, from a single structure, the normalized correlation *C*_*ij*_ between the fluctuations of *i* and *j* (Eq. 22). The same quantity may be calculated from a molecular dynamics trajectory. We compared the predicted and the measured *C*_*ij*_ for all first-coordination-shell pairs of three proteins: KRAS (100 ns) [25], ubiquitin (five runs of 40 ns) [26] and lysozyme (0.78 ns) [27]. Table S1 lists the trajectories and their sources. Table 2 gives the Pearson coefficients and Figure 1 the distributions. Table S2 adds the Cα-Cα distance alone as a third predictor, and Section S2 explains why the Kirchhoff matrix of the whole protein is used. Section S11 gives a sensitivity analysis of Table 2 for the weight function, σ and r_c_. The exponential decay model reproduces the MD correlations with Pearson coefficients of 0.70, 0.62 and 0.67. The GNM gives 0.50, 0.38 and 0.35. The difference persists when the chain neighbors, |*i* − *j*| =1, are excluded, in each half of every trajectory (Table S5), and within single first coordination shells, where the exponential decay model is closer to MD in 84-99% of them (Tables S3 and S4). The exponential decay therefore describes the correlations of the first coordination shell more accurately than the uniform weight. The trajectories, the full statistics and the fluctuations of individual contacts are given in the Supplementary Material (Sections S1-S3).

**Table 2.** Pearson correlation coefficient between the model and the MD values of *C*_ij_ over all pairs of residues *i* and *j* within the same first coordination shell (*d*_ij_ ≤ *r*_*c*_ = 7.8 Å in the reference structure). Non-bonded: |*i* − *j*| > 1. GNM: *w*_*ij*_ = 1 . Exponential: exponential decay model, *w*_*ij*_ = exp(−*d*_*ij*_ / *σ*) with *σ* = 1.5 Å. *C*_*ij*_ is defined in Eq. (22).

|  | **KRAS** | **Ubiquitin** | **Lysozyme** |
|---|---|---|---|
| Pairs (non-bonded) | 742 (577) | 317 (242) | 599 (471) |
| GNM, all pairs | 0.50 | 0.38 | 0.35 |
| Exponential, all pairs | 0.70 | 0.62 | 0.67 |
| GNM, non-bonded pairs | 0.46 | 0.30 | 0.32 |
| Exponential, non-bonded pairs | 0.61 | 0.45 | 0.58 |

**Figure 1.**
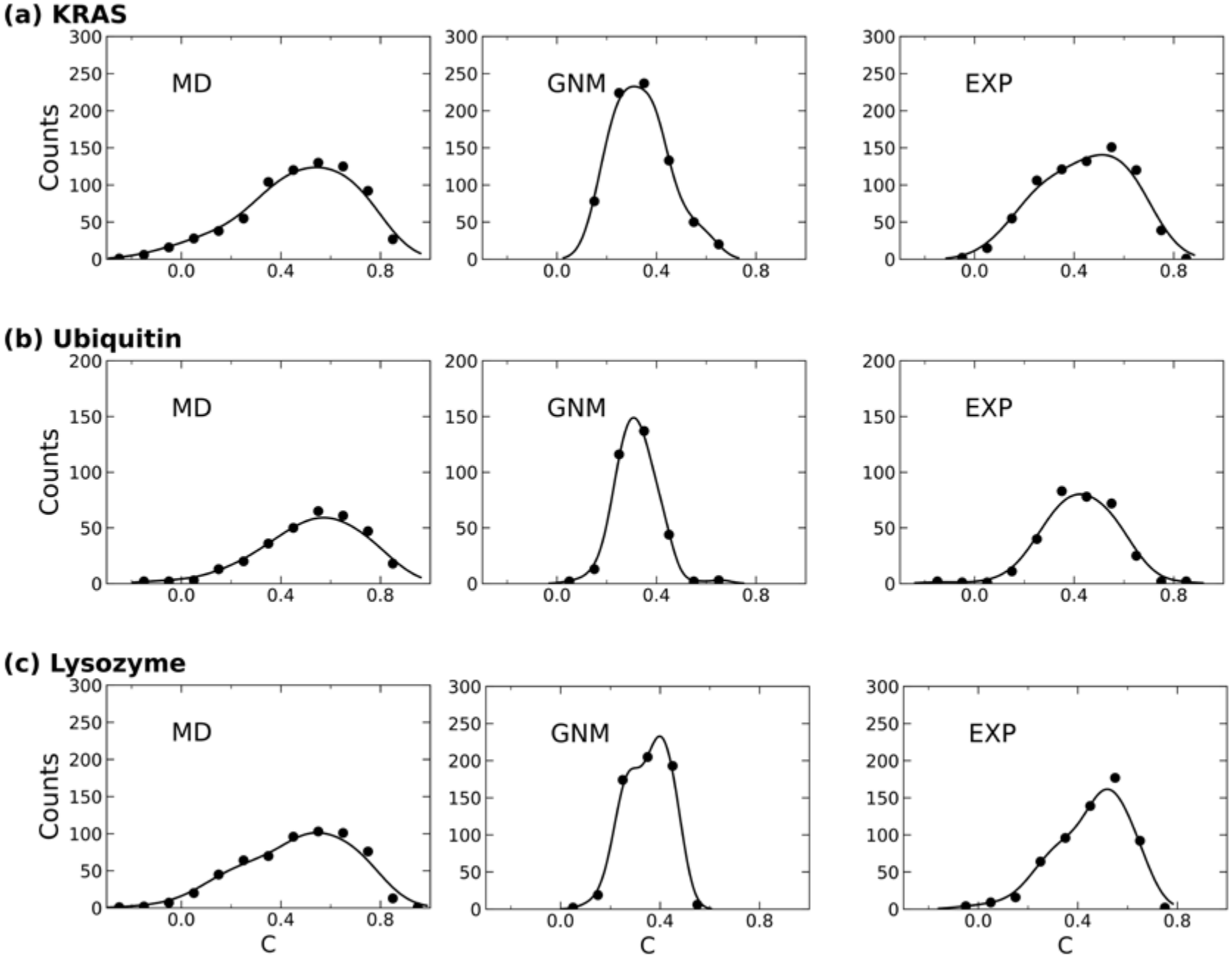
Distributions of the contact correlations *C*_*ij*_ in the first coordination shell. The rows are (a) KRAS, (b) ubiquitin and (c) lysozyme. The columns give *C*_*ij*_ from molecular dynamics (MD), from the Gaussian network model (GNM) and from the exponential decay model (EXP). Residues i and j are in the same first coordination shell when the distance between their Cα atoms in the reference structure, 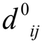, is at most *r*_*c*_ = 7.8 Å. Each pair is counted once. There are 742 pairs for KRAS, 317 for ubiquitin and 599 for lysozyme. The GNM gives every contact the weight *w*_*ij*_ = 1 . The exponential decay model gives each contact the weight *w*_*ij*_ = exp(−*d*_*ij*_ / *σ*), where σ = 1.5 Å. Both models compute *C*_*ij*_ from the Kirchhoff matrix Γ of the whole protein, 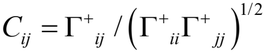 (Eq. 22). Here Γ^+^ is the pseudoinverse of Γ. The MD values come from Cα displacements after superposition on the mean structure. The KRAS trajectory is 100 ns long (101 frames). The ubiquitin trajectory is five 40 ns runs (5000 frames). The lysozyme trajectory is 0.78 ns long (79 frames). The bin width is 0.1 in every panel. Dots are bin counts. Lines are smoothed densities scaled to the counts. Panels in the same row share the vertical scale. In all three proteins, the GNM distribution is narrower than the MD distribution. The exponential decay model is closer to MD.

### 3.2 Distance Dependence of Inclusion Probabilities and Implications for Allosteric Pathway Analysis

Section 3.1 showed that the exponential weight reproduces the MD correlations of the first coordination shell better than the uniform weight. Here we compare how the two weights distribute the inclusion probability *p*_*ij*_ among the contacts. The inclusion probability *p*_*ij*_ is the weighted fraction of spanning trees that contain the contact between residues *i* and *j* (Eq. 7). We first examine single first coordination shells (Figure 2). We then examine all contacts of the whole protein (Figure 3a). Finally, we examine how the two weights change the paths of allosteric communication that are built from *p*_*ij*_ (Figure 3b, c).

**Figure 2.**
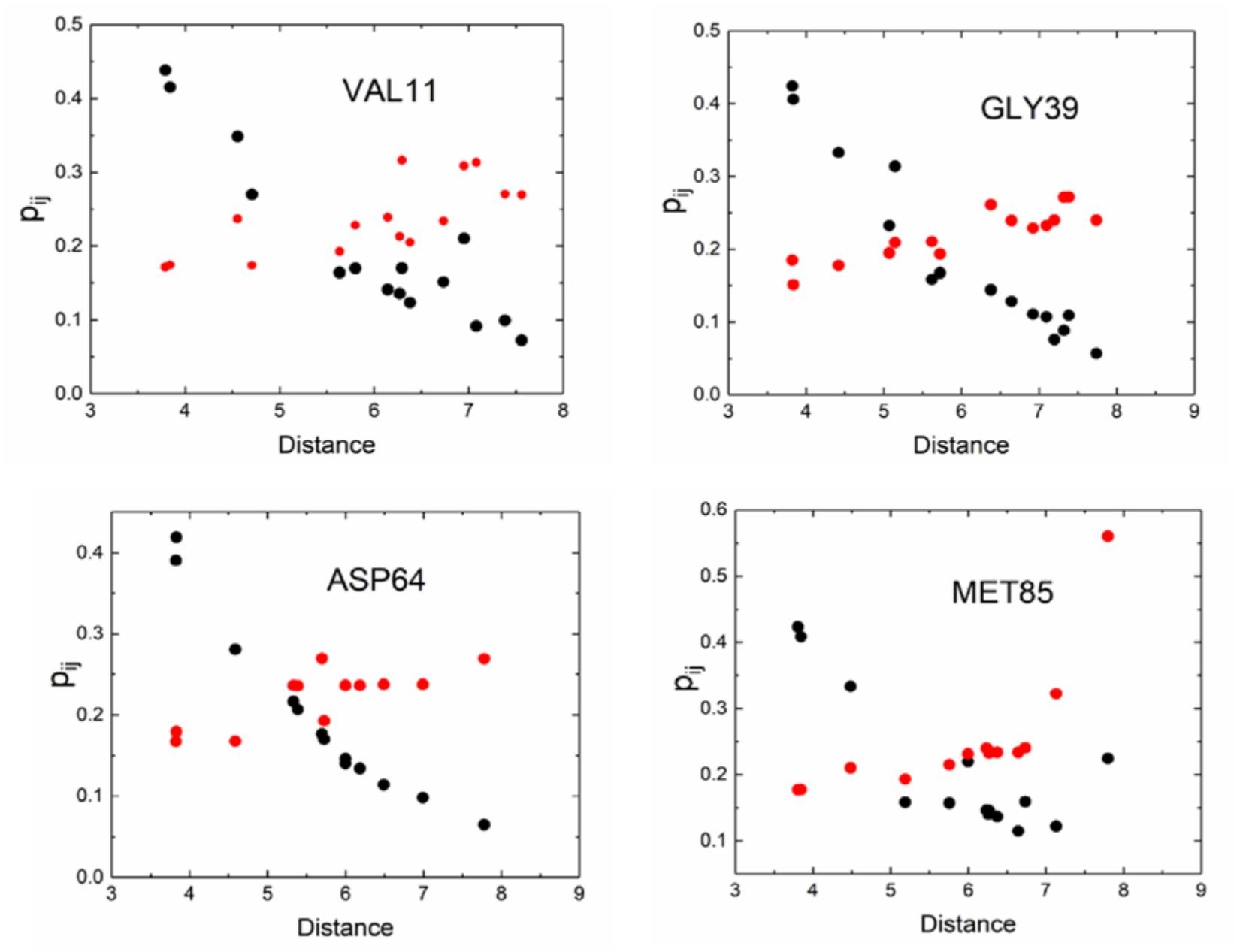
Inclusion probability *p*_*ij*_ of the contacts between a central residue *i* and its neighbors *j* in the isolated first coordination shell of CheY (PDB 3CHY). The central residues are VAL11, GLY39, ASP64 and MET85. Distance is the distance *d*_*ij*_ between the Cα atoms of *i* and *j*, in Å. Black: exponential decay model, *w*_*ij*_ = exp(−*d*_*ij*_ / *σ*), with *σ* = 1.5 Å. Red: GNM, *w*_*ij*_ = 1 . Both models use the cutoff *r*_*c*_ = 7.8 Å and the Kirchhoff matrix Γ^(*i*)^ of the isolated shell. The exponential decay model gives the largest *p*_*ij*_ to the two chain neighbors, at *d*_*ij*_ ≈ 3.8 Å, and *p*_*ij*_ decreases with distance. The GNM gives larger *p*_*ij*_ to distant neighbors than to the chain neighbors.

**Figure 3.**
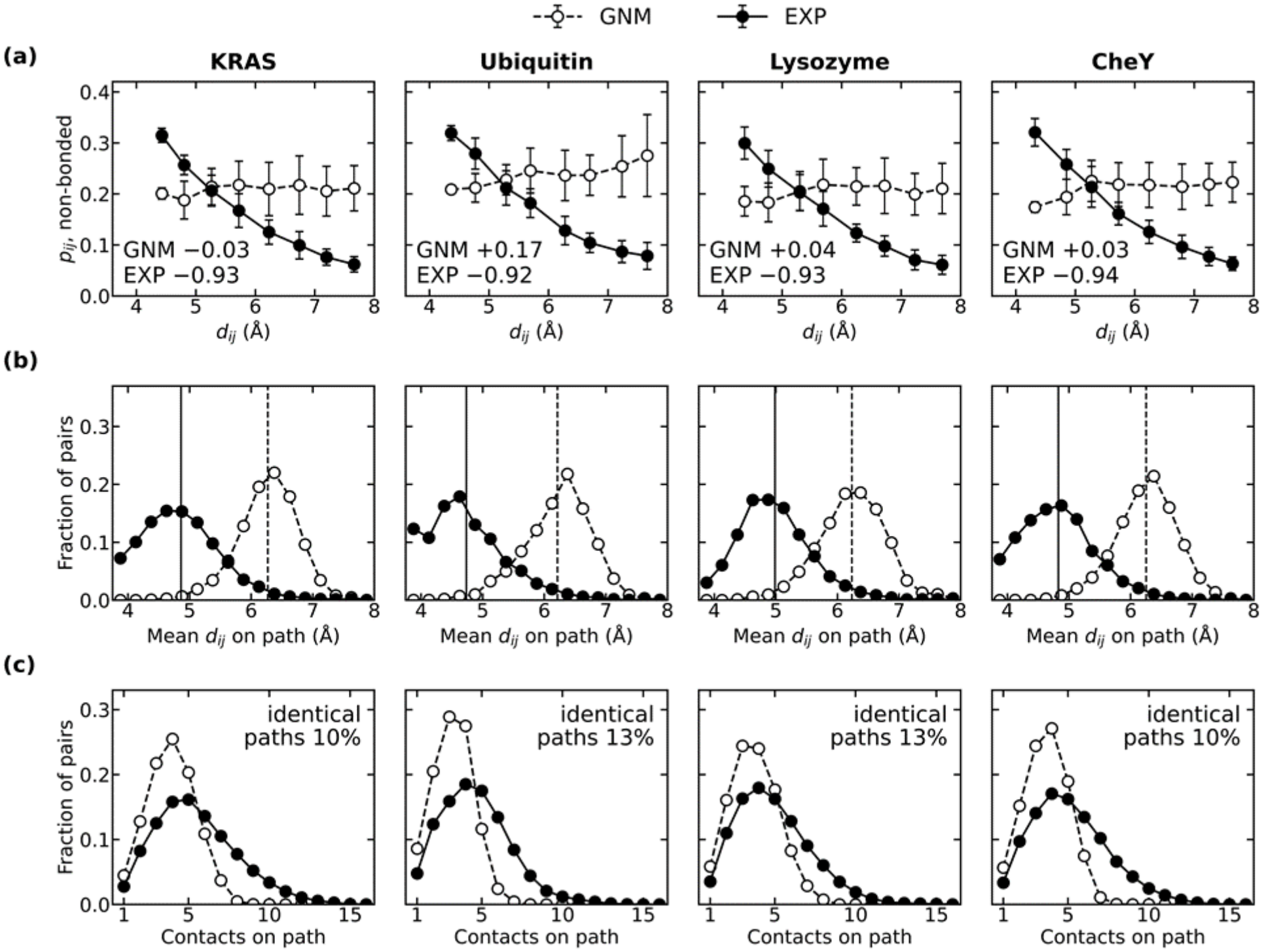
Inclusion probabilities and minimum-cost paths in the whole protein. Open circles and dashed lines: GNM. Filled circles and solid lines: exponential decay model (EXP). The columns are KRAS (PDB 6GOD, residues 1-166), ubiquitin (PDB 1UBQ), lysozyme (PDB 1AKI) and CheY (PDB 3CHY). Both models use the Cα atoms, the cutoff *r*_*c*_ = 7.8 Å and the Kirchhoff matrix Γ of the whole protein. The GNM gives every contact the weight *w*_*ij*_ = 1 . The exponential decay model gives *w*_*ij*_ = exp(−*d*_*ij*_ / *σ*), with *σ* = 1.5 Å. (a) Inclusion probability *p*_*ij*_ = *w*_*ij*_ *R*_*ij*_ against the distance *d*_*ij*_ for non-bonded contacts, |*i* − *j*| > 1. Here *R*_*ij*_ is the effective distance between *i* and *j* in the whole protein. Points are means in bins of 0.5 Å. Bars are standard deviations. The numbers are Spearman rank correlations between *p*_*ij*_ and *d*_*ij*_. (b) Distribution of the mean contact length along the minimum-cost path, over all pairs of residues more than one position apart in sequence. The cost of a contact is −ln *p*_*ij*_. Vertical lines mark the means. (c) Distribution of the number of contacts in the minimum-cost path. Each panel gives the fraction of residue pairs for which the two models give the same path.

Comparing the edge inclusion probability 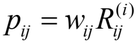 across inter-residue distances *d*_*ij*_ ≤ *r*_*c*_ shows opposite trends in the two models. In conventional 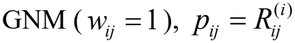 reduces to a purely topological effective distance: peripheral residues near the boundary of the first coordination shell have fewer alternative bypass paths within *S*_*i*_, causing 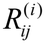, and thus *p*_*ij*_, to increase gently with *d*_*ij*_. Introducing the exponential weight *w*_*ij*_ = exp(−*d*_*ij*_ / *σ*) multiplies this effective distance by a steeply decaying distance scale, causing *p*_*ij*_ to decrease systematically with *d*_*ij*_ and separating the contacts into a high-*p* covalent-like class and a low-*p* steric class. Because this distance decay is a direct structural consequence of the exponential weight rather than an independent empirical discovery, we treat the resulting split (*p*_*ij*_ > 1/ 6 versus *p*_*ij*_ ≤ 1/ 6) (Eq. 14) strictly as an operational combinatorial partition whose physical relevance can be tested against the fraction of MD frames in which each contact is formed (Appendix C, step 4). Even without invoking a sharp threshold, ordering contacts continuously by their inclusion probability *p*_*ij*_ ranks every edge according to its mechanical load-bearing importance rather than its topological degree alone. This distance-resolved probability profile enables two structural and dynamical analyses that are inaccessible to conventional GNM:

1. **Local Backbone Extraction (Appendix C):** Sequentially removing the contacts with the smallest inclusion probabilities *p* _*jk*_ (weak steric constraints) strips away redundant loops until only the *n*_*i*_ −1 essential contacts needed to keep the *n*_*i*_ shell residues connected remain, yielding a candidate covalent-like spanning backbone.
2. **Allosteric Communication Pathway Identification**: Defining edge traversal costs via − ln *p*_*ij*_ transforms the protein contact graph into an information-theoretic network in which minimum-cost paths correspond to chains with the largest product of inclusion probabilities. Whereas minimum cost trajectories in conventional GNM degenerate into minimal hop-count routes that treat loose steric contacts and tight hydrogen bonds identically, minimum-cost paths weighted by − ln *p*_*ij*_ isolate high-stiffness allosteric transmission channels through densely packed structural cores while filtering out steric cages.

Having established how the two models distribute inclusion probabilities within individual isolated shells (Figure 2), we next examine whether this behavior persists across the full contact network of an entire protein and how it affects long-range communication pathways. Figure 3a extends this comparison from isolated shells to all non-bonded contacts (| *i* − *j* |> 1) across four whole proteins, computing *p*_*ij*_ from the full-protein Kirchhoff matrix Γ . While *p*_*ij*_ is nearly independent of inter-residue distance in the GNM (Spearman rank correlation -0.03 to +0.17), it decays steeply with distance in the exponential decay model (-0.94 to −0.92), with the two curves crossing near 5.2 *Å*. This crossing reflects Foster’s identity applied to the whole protein: because both models share the exact same set of contacts across *N* residues, the inclusion probabilities of all contacts, chain neighbors included, in both networks must sum to *N* −1, giving them the exact same mean *p*_*ij*_ over all contacts. Rather than creating new inclusion probability, the exponential weight redistributes this fixed sum from distant steric contacts to short, stiff anchors.

Next, we tested how this shift in inclusion probabilities changes the preferred signaling routes connecting distant residues across the protein. Assigning each contact a cost of − ln *p*_*ij*_ converts the product of inclusion probabilities along a chain of contacts into an additive sum (∑− ln *p*_*ij*_ = − ln ∏ *p*_*ij*_), so that the minimum-cost path between any two residues identifies the sequence of contacts with the largest product of *p*_*ij*_. Using Dijkstra’s algorithm to identify a minimum cost path for every non-adjacent residue pair (| *i* − *j* |> 1), the two models yield the exact same sequence of intermediate contacts for only 10--13% of pairs. Because *p*_*ij*_ is nearly uniform in the GNM, its shortest paths simply minimize the step count, achieving the topological minimum number of hops in 98-100% of pairs by taking long spatial steps with a mean contact length of ≈ 6.2 *Å* (Figure 3b). By contrast, the exponential decay model penalizes loose contacts and routes communication through shorter, stiffer interactions (mean length ≈ 4.8*Å*), resulting in paths with more intermediate steps (Figure 3c). While these results show that the choice of weight function substantially alters predicted allosteric routes, determining which set of pathways better reflects physical signaling requires direct validation against molecular dynamics trajectories. Section S7 gives the path statistics (Table S13) and examples of paths.

### 3.3 Coupling of a Central Residue to the Exterior Environment

While the isolated shell Kirchhoff matrix Γ^(*i*)^ captures direct intra-shell interactions, embedding the first coordination shell into the full protein via Schur-Kron reduction 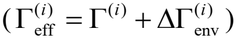 quantifies the net coupling of a central residue *i* to its surrounding tertiary environment. Because eliminating the exterior degrees of freedom 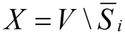 introduces non-negative indirect couplings 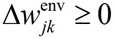 across shell pairs, Rayleigh’s monotonicity principle [28] guarantees that 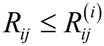 for every first-coordination-shell neighbor *j* ∈ *S*_*i*_. Summing over all *j* ∈ *S*_*i*_ yields a single scalar measure of environmental coupling for residue *i* :

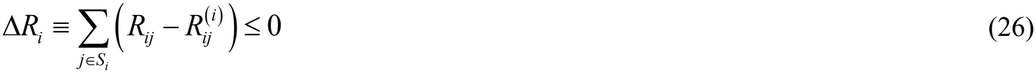

The magnitude | Δ*R*_*i*_ | measures the total reduction in effective distance across residue *i* ‘s first coordination shell contributed by indirect mechanical pathways that exit 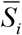, traverse the surrounding protein fold, and re-enter the shell.

Figure 4 displays Δ*R*_*i*_ as a function of the central residue index *i*. The profile separates residues across the sequence into two distinct regimes depending on how strongly their first coordination shells couple to the surrounding protein fold:

**Figure 4.**
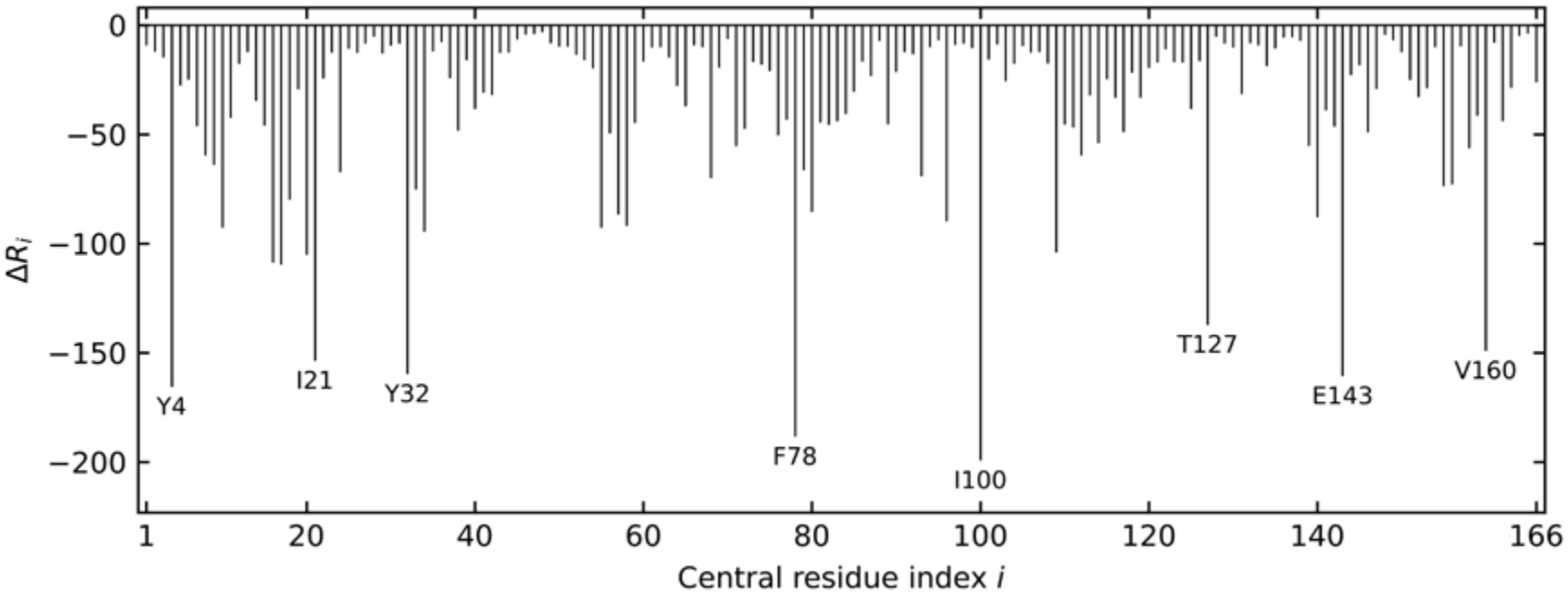
Net coupling of a central residue to the rest of the protein, Δ*R*_*i*_, against the central residue index *i* in KRAS (residues 1-166).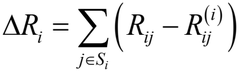 (Eq. 26). 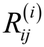 is the effective distance between *i* and its first-coordination-shell neighbor *j* in the Kirchhoff matrix Γ^(*i*)^ of the isolated shell. *R*_*ij*_ is the effective distance in the embedded shell, 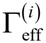, and equals the effective distance in the whole protein. Both use the Cα atoms, *r*_*c*_ = 7.8 Å and *w*_*jk*_ = exp(−*d* _*jk*_ / *σ*), with *σ* = 1.5 Å. The structure is the first frame of the KRAS molecular dynamics trajectory. The rest of the protein adds parallel paths, so Δ*R*_*i*_ ≤ 0 for every residue. Multiplied by *k*_*B*_*T* / *γ*, Δ*R*_*i*_ is the reduction that the rest of the protein produces in the distance fluctuations between residue *i* and its first-coordination-shell neighbors (Eq. 24). The eight deepest minima are labeled.

- **Locally Decoupled / Saturated Residues (** Δ*R*_*i*_ ≈ 0 ): Residues situated on solvent-exposed surface loops or chain termini exhibit Δ*R*_*i*_ ≈ 0 because few exterior pathways bridge their first coordination shell to the rest of the protein. Likewise, residues whose local stiffness is already saturated by strong covalent-like backbone anchors (*j* = *i* ±1) experience minimal additional reduction in effective distance from the external scaffold.
- **Strongly Environment-Coupled Residues (** Δ*R*_*i*_ ≪ 0 ): Pronounced negative troughs occur for residues embedded within tightly packed secondary-structure interfaces and the hydrophobic core. For these residues, the isolated shell substantially overestimates the effective distance to its neighbors because load-bearing mechanical pathways loop through the surrounding tertiary architecture and reinforce the shell from the outside.

Comparing Figure 4 with the intra-shell steric-to-covalent-like ratio *ρ*_*i*_ distinguishes two fundamentally different mechanisms of local stabilization: residues constrained primarily by **intra-shell steric caging** (high *ρ*_*i*_ with small | Δ*R*_*i*_ |) versus residues stabilized by **long-range coupling to the surrounding environment** (large | Δ*R*_*i*_ |), where global fold architecture directly governs local fluctuation amplitudes.Section S8.1 shows how the profile of Figure 4 varies over the MD trajectory (Figure S2) and how it follows burial and packing.

### 3.4 Distance dependence of the steric-to-covalent-like ratio *ρ*_*ij*_

Figure 5 plots the per-edge ratio *ρ*_*ij*_ (Eq. 13) against the distance *d*_*ij*_ for the neighbors *j* of V81, a residue with 16 neigbors in the most crowded environment of KRAS. With exponential weights, *ρ*_*ij*_ increases with distance. The two chain neighbors, at 3.8 Å, have *ρ*_*ij*_ ≈ 1.3 . Most contacts longer than about 6 Å have *ρ*_*ij*_ > 5 and are classified as steric (Eq. 14). I93 is an exception: at 7.7 Å its ratio is about 4.5. With uniform weights, *ρ*_*ij*_ lies between about 2.3 and 5.3 and decreases with distance. The chain neighbors then have the largest ratios and I93 the smallest. The ratio therefore depends on the number of parallel paths as well as on distance, as noted in Section 2.5.

**Figure 5.**
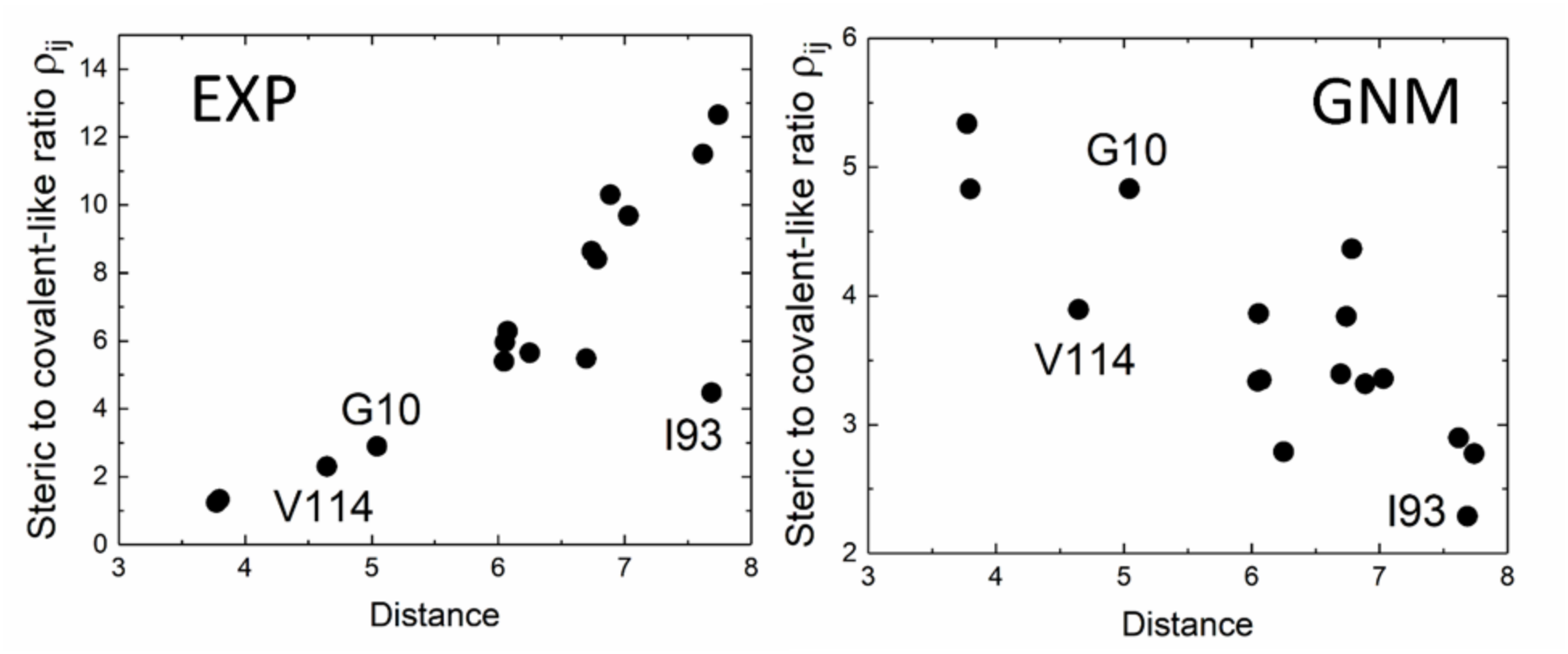
Interactions of V81 of KRAS (PDB 6GOD, residues 1-166) with its 16 neighbors in its first coordination shell. Per-edge steric-to-covalent-like ratio of the contacts. The left panel shows the exponential decay model, *w*_*ij*_ = exp(−*d*_*ij*_ / *σ*) with σ=1.5 Å, and the right panel the uniform GNM weights, *w*_*ij*_ =1. Both use the cutoff r_c_=7.8 Å and the Kirchhoff matrix of the isolated shell. For the central residue i, every neighbor j with d_ij_≤r_c_ is plotted against its Cα-Cα distance d_ij_. **(Left)** Under the exponential weight the inclusion probability p_ij_ decreases steeply with distance and the per-edge ratio 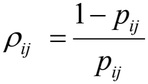 increases steeply with distance, separating close, H-bond-compatible contacts (ρ_ij_<5, covalent-like) from peripheral, steric contacts (ρ_ij_≥5). **(Right)** Under uniform GNM weights p_ij_ reduces to the purely topological effective distance 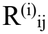, and ρ_ij_ decreases with distance, so peripheral neighbors are classified as more covalent-like than close ones. This is a topological artifact of the uniform weight and is physically wrong: a contact near the cutoff is rarely a covalent-like anchor. The exponential weight reverses the trend. The dashed horizontal line marks the operational threshold ρ∗=5.

## 4. Discussion

The GNM assigns the same spring constant to every contact within the cutoff. In the language of polymer networks, it treats every contact as a bond of a phantom network. The present model keeps the GNM contacts and changes only their weights. Each weight decays exponentially with the Cα-Cα distance (Eq. 2). Three results follow from this single change.

First, the exponential decay model reproduces the MD correlations of first-coordination-shell pairs better than the GNM in all three proteins (Table 2, Figure 1). The improvement remains when the chain neighbors are excluded. It is therefore not an effect of the covalent bonds alone.

Second, the two weights distribute the inclusion probability differently (Figures 2, 3a and 5). Foster’s identity fixes the sum of the inclusion probabilities (Eq. 8). The exponential weight does not change this sum. It moves inclusion probability from distant contacts to close contacts and to the chain neighbors.

With uniform weights, the inclusion probability reflects only the number of parallel paths. Peripheral neighbors, which have fewer parallel paths, then appear more covalent-like than chain neighbors.

Third, the two weights give different minimum-cost paths (Figures 3b and 3c). The GNM paths use few, long contacts. The paths of the exponential decay model use more, short contacts. The present calculations do not show which set of paths is correct.

The inclusion probability has a direct physical meaning. By Eq. (25), *p* _*jk*_ is the distance variance of a contact in the network divided by the variance of the same spring in isolation. A contact with *p* _*jk*_ near one fluctuates almost as a free spring. A contact with small *p* _*jk*_ is held by parallel paths. Its distance fluctuates much less than that of the same spring alone. Sections S3 and S4 compare these distance variances with MD.

The Schur complement shows that an isolated shell is not a closed system. The rest of the protein adds parallel paths and can only lower the effective distances in the shell (Eq. 26, Figure 4). An isolated shell therefore overestimates the distance fluctuations of its contacts.

The study has limitations. The decay length *σ* = 1.5 Å and the cutoff *r*_*c*_ = 7.8 Å were fixed (Sections S3.2 and S11 vary them). The operational threshold *ρ*^*^ = 5 depends on both values. The MD trajectories differ in length. The lysozyme trajectory is only 0.78 ns long. The classification of contacts has not yet been compared with contact occupancies in MD (Appendix C, step 4). The minimum-cost paths have not been compared with paths derived from MD or with other network path methods [29].

Two extensions follow directly. The classification can be tested against MD contact occupancies. The Schur-Kron reduction can project ligand binding, partner association or distal mutations onto a single first coordination shell.Section S8.2 gives a first example: the elimination of GTP and Mg^2+^ from KRAS.

## 5. Conclusions

Replacing the uniform GNM weight by an exponential weight within the same cutoff changes the description of the first coordination shell. The spanning-tree inclusion probability splits each contact into a covalent-like share and a steric share. The ratio of the two shares classifies each neighbor (Eq. 14). With exponential weights, close contacts fall in the covalent-like class and distant contacts in the steric class. With uniform weights, distant contacts receive larger covalent-like shares than close ones. This classification is defined by the model. It has not yet been compared with contact occupancies in MD. In the three proteins with MD trajectories, KRAS, ubiquitin and lysozyme, the exponential decay model reproduces the MD correlations of the first coordination shell better than the GNM. The model adds one parameter to the GNM, the decay length *σ*.

## Appendix A. Uniqueness of the Exponential Weight

Postulates 1, 3 and 4 determine *w*(*r*) within the cutoff. Postulate 3 gives

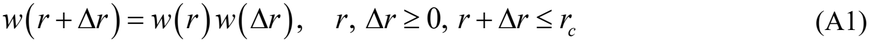

Right differentiability at zero gives *w*(Δ*r*) → 1 as Δ*r* → 0 . Equation (A1) then gives right continuity.

The identity *w*(*r* − Δ*r*) = *w*(*r*) / *w*(Δ*r*) gives left continuity.

Subtract *w*(*r*) from Eq. (A1) and divide by Δ*r*.

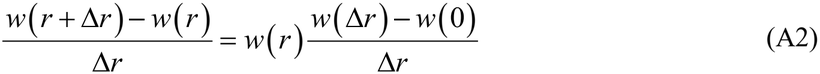

Postulate 4 gives the right derivative. The same difference quotient at *r* − Δ*r*, together with continuity, gives the left derivative. Thus

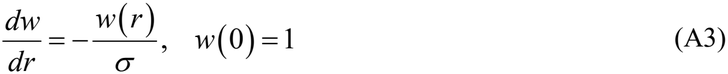

The solution is

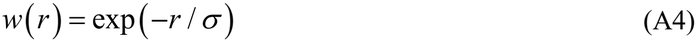

This is Eq. (2) within the cutoff.

Since *w*(*r*) > 0 and *σ* > 0, Eq. (A3) gives strict decay. This proves Postulate 2.

Postulates 1, 2 and 4 also admit

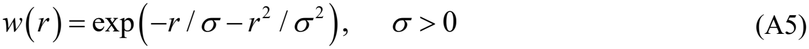

The ratio *w*(*r* + Δ*r*) / *w*(*r*) for Eq. (A5) depends on *r*. Postulate 3 excludes this weight.

## Appendix B. Fiedler Sensitivity of a Contact

Let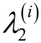 be the second eigenvalue of Γ^(*i*)^ and let 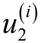 be its unit eigenvector. Assume that 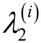 is simple. Apply first-order perturbation theory to the change in Γ^(*i*)^ in Section 2.4.

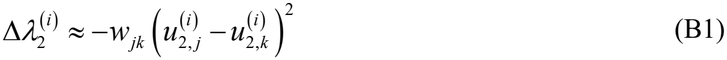

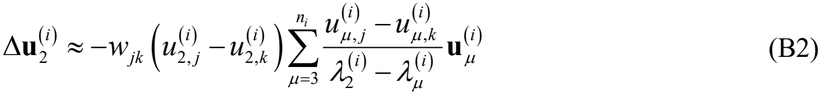

The uniform mode gives zero in Eq. (B2). Equation (B1) ranks the first-order decreases by the contact weight times the squared difference of the eigenvector components at its ends. Table B1 summarizes the changes in the mode.

**Table B1.**
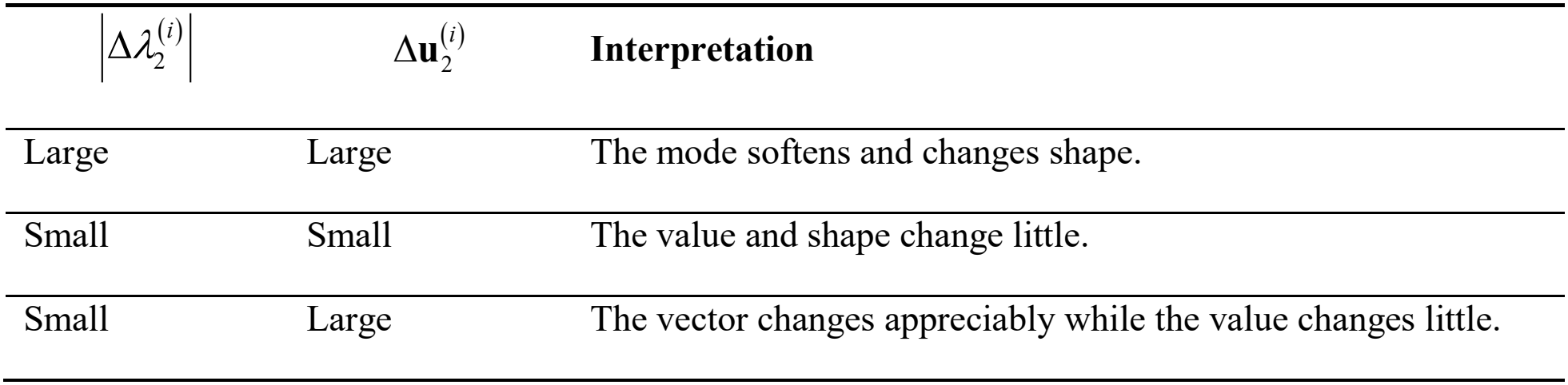
First-order changes in the Fiedler value and vector.

| \|Δ*λ*<sub>2</sub><sup>(*i*)</sup>\| | Δ**u**<sub>2</sub><sup>(*i*)</sup> | **Interpretation** |
|---|---|---|
| Large | Large | The mode softens and changes shape. |
| Small | Small | The value and shape change little. |
| Small | Large | The vector changes appreciably while the value changes little. |

## Appendix C. Contact Classification and Shell Pruning Apply the classification in Section 2.5 to the isolated shell.

1. Build Γ^(*i*)^ with the weights in Eq. (2). The calculations in Section 3 use *r*_*c*_ = 7.8 Å and *σ* = 1.5 Å. Compute 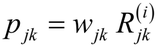for each active contact.
2. Classify the contacts incident to residue *i* using Eqs. (13) and (14). Compute *ρ*_*i*_ from Eq. (16).
3. Remove the contact with the smallest *p* _*jk*_. Recompute the probabilities on the remaining graph. Repeat until *n*_*i*_ −1 contacts remain. A contact with *p* _*jk*_ < 1 can be removed without disconnecting the graph. The retained contacts form a candidate backbone.
4. To test the classification, compare the fraction of molecular dynamics frames in which the Cα-Cα distance of the contact is at most *r*_*c*_ for the two classes in step 2. Compare contacts within narrow ranges of reference distance.

## Appendix D. Contact Compliance and Mean Spring Energy

Apply equal and opposite forces of magnitude *f* along the reference line joining residues *j* and *k*. The mean longitudinal extension is *f R*_*jk*_ / *γ*. At zero applied force, Eq. (24) gives

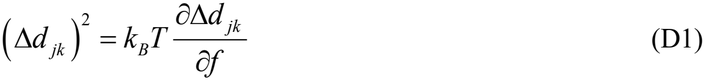

This is the thermal fluctuation relation for the longitudinal extension and its conjugate force [20].

The contact energy is *ε* _*jk*_ = *γ w*_*jk*_ |Δ*x*_*j*_ − Δ*x*_*k*_|^2^/ 2 . Equation (23) gives its mean.

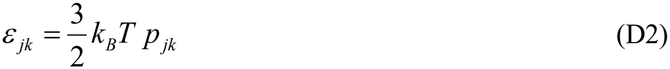

For the isolated shell, use its inclusion probabilities in Eq. (D2). Sum over the active contacts and apply Eq. (8).

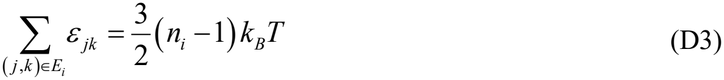

The sum gives *k*_*B*_ *T* / 2 for each of the 3(*n*_*i*_ −1) internal scalar modes.

Multiplying Δ*R*_*i*_ in Section 3.3 by *k*_*B*_ *T* / *γ* gives the change in the sum of longitudinal distance variances on embedding the shell. The change is nonpositive.

## Supplementary Material

The Supplementary Material contains: S1, data and methods (Table S1); S2, correlations in the first coordination shell (Tables S2-S5); S3, distance variances of individual contacts (Tables S6-S8); S4, inclusion probability and distance variance in four KRAS shells (Table S9, Figure S1); S5, distance dependence of the coupling in molecular dynamics (Tables S10 and S11); S6, B-factors (Table S12); S7, inclusion probabilities and minimum-cost paths (Table S13); S8, embedding the shell in the protein, and elimination of GTP and Mg^2+^ from KRAS (Table S14, Figure S2); S9, sensitivity of the contact classification to the threshold (Table S15); S10, derivations of Eqs. (8), (9), (11), (19), (23) and (24); S11, sensitivity of Table 2 to the weight function, σ and r_c_ (Table S16); S12, code and data.

## Data availability statement

The data that support the findings of this study are openly available at the following DOI: https://doi.org/10.5281/zenodo.24718095. The archive holds the scripts and the processed data. The molecular dynamics trajectories are available from their sources (Table S1).

## References

[1] Haliloglu T, Bahar I and Erman B 1997 Gaussian dynamics of folded proteins Physical Review Letters 79 3090–3

[2] Bahar I, Atilgan A R and Erman B 1997 Direct evaluation of thermal fluctuations in proteins using a single-parameter harmonic potential Fold Des 2 173–81

[3] Flory P J 1976 Statistical thermodynamics of random networks Proceedings of the Royal Society of London. A. Mathematical and Physical Sciences 351 351–80

[4] Flory P J and Erman B 1982 Theory of Elasticity of Polymer Networks .3. Macromolecules 15 800–6

[5] Flory P 1977 Theory of elasticity of polymer networks. The effect of local constraints on junctions The Journal of Chemical Physics 66 5720–9

[6] Erman B and Flory P J 1982 Relationships between Stress, Strain, and Molecular Constitution of Polymer Networks - Comparison of Theory with Experiments Macromolecules 15 806–11

[7] Erman B and Flory P J 1978 Theory of elasticity of polymer networks. II. The effect of geometric constraints on junctions The Journal of Chemical Physics 68 5363–9

[8] Xia K, Opron K and Wei G-W 2015 Multiscale Gaussian network model (mGNM) and multiscale anisotropic network model (mANM) The Journal of chemical physics 143

[9] Senguler Ciftci F and Erman B 2026 Flexibility Drives Information Flow in Proteins: Fluctuation Potential Gradients Dictate Directional Entropy Transfer bioRxiv 2026.08. 14.744694

[10] Senguler Ciftci F and Erman B 2026 The Geometry of Allostery: A Laplacian Minor Hierarchy for Many-Body Protein Communication Proteins, Structure, Function and Bioinformatics doi:10.1002/prot.70188

[11] Senguler Ciftci F and Erman B 2026 Spanning-Tree Thermostatistics of Protein Allostery: An Exact Kirchhoff Framework with Application to Oncogenic KRAS Physical Biology Accepted 000

[12] Senguler Ciftci F and Erman B 2026 Generalizing the Gaussian Network Model: Spanning-Tree Thermodynamics Shows Entropy-Driven KRAS Activation Proteins: Structure, Function and Bioinformatics 1–15

[13] Biggs N 1993 Algebraic graph theory ((Cambridge university press, 2nd. ed): (Cambridge university press, 2nd. ed))

[14] Lyons R 2003 Determinantal probability measures Publications Mathématiques de l’IHÉS 98 167–212

[15] Foster R M 1949 The average impedance of an electrical network Contributions to Applied Mechanics (Reissner Anniversary Volume) 333 333–40

[16] Dorfler F and Bullo F 2012 Kron reduction of graphs with applications to electrical networks IEEE Transactions on Circuits and Systems I: Regular Papers 60 150–63

[17] Hinsen K 1998 Analysis of domain motions by approximate normal mode calculations Proteins: Struct. Funct. Genet. 33 417–29

[18] Yang L, Song G and Jernigan R L 2009 Protein elastic network models and the ranges of cooperativity Proceedings of the National Academy of Sciences 106 12347–52

[19] Burton R and Pemantle R 1993 Local characteristics, entropy and limit theorems for spanning trees and domino tilings via transfer-impedances Ann. Probab. 21(3) 1329–71

[20] Klein D J and Randic M 1993 Resistance distance Journal of Mathematical Chemistry 12 81–95

[21] Erman B 2026 The Gaussian network model as a framework for allosteric analysis: dynamic distance, edge centrality, and entropy sensitivity in KRAS Physical Biology 23 016005

[22] Toselli A and Widlund O B 2005 Domain Decomposition Methods—Algorithms and Theory: Springer) pp 311–35

[23] Devriendt K 2022 Effective resistance is more than distance: Laplacians, simplices and the Schur complement Linear Algebra and its Applications 639 24–49

[24] Callen H B 1985 Thermodynamics and an introduction to thermostatistics: Wiley)

[25] Roet S, Swenson D and Vreede J 2020 Hundred nanosecond molecular dynamics simulation of the G domain of K-Ras4B figshare doi:10.6084/m9.13135976.v1

[26] Aina S, Hsueh S and Plotkin S 2023 Molecular dynamics-generated ensemble dataset of ubiquitin; for “PROTHON: a local order parameter-based method for efficient comparison of protein ensembles” Zenodo doi:10.5281/zenodo.7792288

[27] Lemkul J A 2018 From proteins to perturbed Hamiltonians: a suite of tutorials for the GROMACS-2018 molecular simulation package Living Journal of Computational Molecular Science 1 5068

[28] Doyle P G and Snell J L 1984 Random walks and electric networks vol 22: American Mathematical Soc.)

[29] Wu N, Yaliraki S N and Barahona M 2022 Prediction of protein allosteric signalling pathways and functional residues through paths of optimised propensity Journal of Molecular Biology 434 167749

