## Supplementary_Material_1 for "Effect of Constraints on the Fluctuations and Interactions of Residues in the Gaussian Network Model"


Equation, table, figure and section numbers without the prefix S refer to the main text. All symbols are those of the main text. The few symbols used only here are defined where they first appear.


**Contents.** S1 Data and methods. S2 Correlations in the first coordination shell. S3 Fluctuations of individual contacts. S4 Inclusion probability and distance variance in four KRAS shells. S5 Distance dependence of the coupling in molecular dynamics. S6 B-factors. S7 Inclusion probabilities and minimum-cost paths. S8 Embedding the shell in the protein. S9 Sensitivity of the contact classification to $\rho^*$. S10 Derivations. S11 Sensitivity to the weight function and its parameters. S12 Code and data.


### S1. Data and methods

#### S1.1 Structures and trajectories

Table S1 lists the molecular dynamics (MD) trajectories. The ubiquitin ensemble is folded. Its median Cα root-mean-square deviation from the starting structure is 1.5 Å, and 0.8 Å for residues 1–71. Its median fraction of native Cα contacts is 0.99. The minimum-cost paths of Section 3.2 use crystal structures: KRAS (PDB 6GOD, residues 1–166), ubiquitin (1UBQ), lysozyme (1AKI) and CheY (3CHY).

**Table S1.** Molecular dynamics trajectories. The reference structure gives the distances $d_{ij}$ that define the contacts and the weights. KRAS is the G domain bound to GTP and $Mg^{2+}$. Adenylate kinase is used only in Sections S3.3 and S5.2.

| Protein | Residues | Source | Simulation | Frames used | Reference structure |
| --- | --- | --- | --- | --- | --- |
| KRAS | 1–166 | Roet, Swenson and Vreede 2020 [S1] | GROMACS 4.6.5, AMBER99SB-ILDN, TIP3P, 0.15 M salt, 310 K, 100 ns | 101, 1 ns apart | frame 0 |
| Ubiquitin | 1–76 | Aina, Hsueh and Plotkin 2023 [S2, S3] | GROMACS 2019.2, CHARMM36m, TIP3P, 300 K, from 1UBQ, five independent runs | 5000, 40 ps apart (five runs of 40 ns) | topology file of the source |
| Lysozyme | 1–129 | GROMACS tutorial, Lemkul 2018 [S4]; trajectory [S9] | AMBER94, TIP3P, 300 K, from 1AKI, 0.78 ns | 79, 10 ps apart | frame 0 |
| Adenylate kinase (*E. coli*, apo) | 214 Cα | MDSubSampler test data [S5] | from 4AKE; force field not stated in the source; 1 µs | 1000, 1 ns apart | mean structure |

### S1.2 Models

Each residue is one node at its Cα atom. Residues $i$ and $j$ are in contact when $d_{ij} \leq r_c = 7.8$ Å in the reference structure. The GNM gives every contact the weight $w_{ij} = 1$. The exponential decay model gives the weight $w_{ij} = \exp\left(-d_{ij}/\sigma\right)$, with $\sigma = 1.5$ Å (Eq. 2). The value of $\sigma$ was fixed before the MD analyses. It was not fitted to any trajectory. It is the B-factor optimum on the 30-protein benchmark without a cutoff (Section S6).

The pseudoinverse of the Kirchhoff matrix of the whole protein is computed exactly:

$$\Gamma^{+} = (\Gamma + J/N)^{-1} - J/N \tag{S1}$$

Here $J$ is the $N \times N$ matrix whose elements are all 1. A numerical pseudoinverse with the default tolerance can keep the uniform mode of the exponential model. For CheY this gave errors of order $10^{13}$. The sum of the inclusion probabilities then fell to 124.4 instead of $N - 1 = 127$. Equation (S1) restores Foster’s identity, $\sum p_{ij} = N - 1$, in both models.

The effective distance is $R_{ij} = \Gamma_{ii}^{+} + \Gamma_{jj}^{+} - 2\Gamma_{ij}^{+}$. This is $\mathbf{b}_{ij}^{\mathsf{T}} \Gamma^{+} \mathbf{b}_{ij}$ of Section 2.7. The inclusion probability is $p_{ij} = w_{ij} R_{ij}$ (Eq. 7). For the isolated shell, $\Gamma^{(i)}$ replaces $\Gamma$ and $R_{ij}^{(i)}$ replaces $R_{ij}$.

### S1.3 Quantities from molecular dynamics

The chain is made whole in every frame. The frames are superposed iteratively on the mean structure, using all Cα atoms. $\Delta x_j$ is the displacement of the Cα atom of residue $j$ from its mean position. The MD value of $C_{jk}$ is $\langle \Delta x_j \cdot \Delta x_k \rangle / \left( \langle \left| \Delta x_j \right|^2 \rangle \langle \left| \Delta x_k \right|^2 \rangle \right)^{1/2}$. This is the MD counterpart of Eq. (22).

The MD distance variance $\langle \left( \Delta d_{jk} \right)^2 \rangle$ is computed from the distance $d_{jk}$ in each frame. It needs no superposition. Chain neighbors, $|i - j| = 1$, are called bonded. All other pairs are called non-bonded.

### S1.4 Statistics

Correlations between model and MD values of $C_{ij}$ are Pearson coefficients. Correlations involving variances, effective distances and inclusion probabilities are Spearman coefficients. Per-shell coefficients are compared with the Wilcoxon signed-rank test. Uncertainties come from block bootstrap or jackknife over the trajectory, or from bootstrap over residues. Pairs that share a residue are not independent. Pooled coefficients are therefore given without p-values.

### S1.5 Independent checks

- An independent superposition (Kabsch fit) and Eq. (S1) reproduce Table 2 to four decimals.

- In the KRAS shells, $p_{ij}$ was computed in three ways. The first is Eq. (7). The second is the deletion formula $p_{jk} = 1 - Z_{i,\backslash e}/Z_i$, from Eq. (9). The two agree to $1 \times 10^{-14}$ in both models.

- The third is Wilson’s algorithm [S6], with 20,000 random spanning trees per shell. Its largest deviation from Eq. (7) is 0.009. This is within the sampling error.

- Foster’s identity (Eq. 8) holds in every shell for both models.
- The whole-protein effective distance from a grounded inverse agrees with Eq. (S1) to $7 \times 10^{-15}$ (relative).

### S2. Correlations in the first coordination shell

This section supports Section 3.1 and Table 2.

**Table S2.** Pearson coefficient between model and MD values of $C_{ij}$ for all contacts, that is, all pairs with $d_{ij} \leq 7.8$ Å in the reference structure. Model values come from the Kirchhoff matrix of the whole protein (Eq. 22). The last row uses $-d_{ij}$ alone as the predictor. Pairs: KRAS 742 (577 non-bonded), ubiquitin 317 (242), lysozyme 599 (471).

| Predictor | KRAS, all | KRAS, non-bonded | Ubiquitin, all | Ubiquitin, non-bonded | Lysozyme, all | Lysozyme, non-bonded |
|---|---|---|---|---|---|---|
| Exponential decay model | 0.70 | 0.61 | 0.62 | 0.45 | 0.67 | 0.58 |
| GNM | 0.50 | 0.46 | 0.38 | 0.30 | 0.35 | 0.32 |
| Distance alone | 0.68 | 0.47 | 0.71 | 0.49 | 0.72 | 0.52 |

The exponential decay model is higher than the GNM in every column. Over all pairs, distance alone matches or exceeds the exponential decay model. It is lower than the exponential decay model for the non-bonded pairs of KRAS and lysozyme. It is higher for the non-bonded pairs of ubiquitin. The GNM is lower than distance alone in every column.

A wider pair set contains every pair of residues that belong to one first coordination shell. Two neighbors $j$ and $k$ of a common central residue are then included even when $d_{jk} > r_c$, up to $2r_c$ apart. This set gives higher and closer coefficients. For KRAS (2410 pairs) the exponential decay model gives 0.75 and the GNM 0.70. For ubiquitin (893 pairs) they are 0.75 and 0.72. The main text and Table S2 use the contacts.

**Table S3.** Coefficients computed within single first coordination shells. For each central residue $i$, the pairs are $(i,j)$ with $j \in S_i$. Shells with fewer than four neighbors are omitted. The second and third rows give the median over shells of the Pearson coefficient between model and MD values of $C_{ij}$. The last row gives the fraction of shells in which the exponential decay model has the higher coefficient. The Wilcoxon signed-rank test gives $P \leq 3 \times 10^{-13}$.

| | KRAS | Ubiquitin | Lysozyme |
|---|---|---|---|
| Median, exponential decay model | 0.84 | 0.88 | 0.85 |
| Median, GNM | 0.64 | 0.59 | 0.56 |
| Shells with exponential higher | 84% | 99% | 90% |

**Table S4.** The per-shell test of Table S3 with three pair sets, for KRAS and ubiquitin. Median over shells of the Pearson coefficient between model and MD values of $C_{ij}$, and the fraction of shells in which the exponential decay model is higher.

| Pairs used for shell $i$ | KRAS, exponential | KRAS, GNM | KRAS, exponential higher | Ubiquitin, exponential | Ubiquitin, GNM | Ubiquitin, exponential higher |
|---|---|---|---|---|---|---|
| $(i,j), j \in S_i$ (Table S3) | 0.84 | 0.64 | 84% | 0.88 | 0.59 | 99% |
| All pairs in $S_i$ and $i$ | 0.87 | 0.79 | 90% | 0.92 | 0.84 | 93% |
| Contacts in $S_i$ and $i$ | 0.79 | 0.51 | 93% | 0.84 | 0.56 | 100% |

The fraction depends on the pair set. It lies between 84% and 100% in every case.

Table S5 gives the coefficients in consecutive blocks of each trajectory. Each block was superposed on its own mean structure. The ubiquitin trajectory consists of five 40 ns runs (Table S1). Its five blocks of 1000 frames therefore approximate the individual runs. The exponential decay model is higher than the GNM in every block, for all pairs and for the non-bonded pairs. Distance alone is higher than the exponential decay model in every ubiquitin block. In KRAS it is higher by at most 0.03 in the second half and in the last two quarters. The lysozyme trajectory, 79 frames, was not split.

**Table S5.** Pearson coefficient between model and MD values of $C_{ij}$ in blocks of the KRAS and ubiquitin trajectories. Pairs as in Table S2. Distance alone uses $-d_{ij}$ as the predictor.

| Trajectory | Block | Frames | Exponential, all | GNM, all | Distance alone, all | Exponential, non-bonded | GNM, non-bonded |
|---|---|---|---|---|---|---|---|
| KRAS | full | 101 | 0.70 | 0.50 | 0.68 | 0.61 | 0.46 |
| KRAS | 1 of 2 | 50 | 0.67 | 0.47 | 0.63 | 0.57 | 0.43 |
| KRAS | 2 of 2 | 51 | 0.69 | 0.44 | 0.71 | 0.59 | 0.40 |
| KRAS | 1 of 4 | 25 | 0.63 | 0.44 | 0.58 | 0.52 | 0.40 |
| KRAS | 2 of 4 | 25 | 0.69 | 0.49 | 0.66 | 0.60 | 0.46 |
| KRAS | 3 of 4 | 25 | 0.66 | 0.44 | 0.66 | 0.55 | 0.39 |
| KRAS | 4 of 4 | 26 | 0.68 | 0.43 | 0.71 | 0.57 | 0.38 |
| Ubiquitin | full | 5000 | 0.62 | 0.38 | 0.71 | 0.45 | 0.30 |
| Ubiquitin | 1 of 2 | 2500 | 0.69 | 0.43 | 0.78 | 0.55 | 0.36 |
| Ubiquitin | 2 of 2 | 2500 | 0.55 | 0.35 | 0.64 | 0.38 | 0.26 |
| Ubiquitin | 1 of 5 | 1000 | 0.75 | 0.48 | 0.79 | 0.62 | 0.41 |
| Ubiquitin | 2 of 5 | 1000 | 0.70 | 0.47 | 0.75 | 0.56 | 0.39 |
| Ubiquitin | 3 of 5 | 1000 | 0.46 | 0.24 | 0.58 | 0.27 | 0.13 |
| Ubiquitin | 4 of 5 | 1000 | 0.66 | 0.45 | 0.70 | 0.54 | 0.40 |
| Ubiquitin | 5 of 5 | 1000 | 0.68 | 0.46 | 0.74 | 0.56 | 0.42 |

The correlation $C_{ij}$ can also be computed from the isolated shell alone, with $\Gamma^{(i)+}$ in place of $\Gamma^{+}$. The GNM then gives the wrong sign: its pooled Pearson coefficient with MD is −0.33 to −0.44.

The exponential decay model gives +0.51 to +0.59. The cause is that every row of a pseudoinverse sums to zero. The diagonal element is positive, so the off-diagonal elements of a row are negative on average. In a network of 10–15 residues this bias is large. Embedding the shell in the protein removes this artifact. The main text therefore uses the whole-protein $\Gamma^+$.

### S3. Fluctuations of individual contacts

#### S3.1 Effective distance and MD distance variance

Equation (24) predicts that the distance variance of a contact is proportional to its effective distance. Table S6 tests this prediction contact by contact.

**Table S6.** Median over first coordination shells of the Spearman coefficient between the MD distance variance $\langle(\Delta d_{ij})^2\rangle$ and each predictor. The contacts are those between the central residue $i$ and its neighbors $j$. The isolated shell is used. With $w_{ij} = 1$, $R_{ij}^{(i)} = p_{ij}$. Values are KRAS / ubiquitin / lysozyme.

| Predictor | All neighbors | Non-bonded neighbors |
| --- | --- | --- |
| $R_{ij}^{(i)}$, exponential decay model | 0.80 / 0.74 / 0.77 | 0.60 / 0.46 / 0.59 |
| $R_{ij}^{(i)}$, GNM | 0.59 / 0.49 / 0.48 | 0.37 / 0.23 / 0.26 |
| $d_{ij}$ alone | 0.68 / 0.70 / 0.72 | 0.35 / 0.32 / 0.41 |
| $p_{ij}$, exponential decay model | −0.45 / −0.54 / −0.50 | +0.16 / −0.03 / −0.05 |

The effective distance of the exponential decay model ranks the distance variances better than the GNM and better than distance alone. This holds in all three proteins, for all neighbors and for non-bonded neighbors. The inclusion probability of the exponential decay model correlates negatively with the variance. This correlation comes from the chain neighbors. Among non-bonded neighbors it vanishes.

#### S3.2 Tertiary contacts of KRAS in the whole protein

**Table S7.** Spearman coefficient between the MD distance variance and the whole-protein effective distance $R_{ij}$ for the tertiary contacts of KRAS ($|i - j| \geq 4$, $d_{ij} \leq 7.8$ Å, 336 contacts). The partial coefficients remove the effect of $d_{ij}$.

| | GNM | Exponential decay model | Distance alone |
| --- | --- | --- | --- |
| Spearman coefficient | 0.46 | 0.67 | 0.41 |
| Partial, linear rank control for $d_{ij}$ | 0.42 | 0.58 | – |
| Partial, control by distance bins | 0.43 | 0.61 | – |

The 95% confidence interval of the difference (exponential minus GNM) is [0.05, 0.38]. It was obtained by bootstrap over blocks of residues. The difference persists at other cutoffs. At $r_c = 7.0$ Å the coefficients are 0.46 (GNM) and 0.59 (exponential). At 8.5 Å they are 0.40 and 0.67. At 10 Å they are 0.28 and 0.61.

The decay length has little effect on global observables. Over all residue pairs of KRAS, the Pearson coefficient between model and MD values of $C_{ij}$ is 0.645 at $\sigma = 1.5$ Å, 0.645 at 3.0 Å and 0.635 for the GNM ($\sigma \to \infty$). The Pearson coefficient for the mean-square fluctuations of the residues is 0.733, 0.722 and 0.675.

#### S3.3 Is the fluctuation of a contact isotropic?

Equation (24) assumes that one third of the mean-square relative displacement lies along the contact. Table S8 tests this assumption in MD.

**Table S8.** Mean-square component of the relative displacement along the contact, divided by one third of the mean-square relative displacement. Tertiary pairs ($|i - j| \geq 4$), averaged in 1.5 Å distance shells. A value of 1 means isotropic fluctuation.

| $d_{ij}$ **(Å)** | **5.25** | **6.75** | **8.25** | **14.25** | **23.25** |
| --- | --- | --- | --- | --- | --- |
| KRAS | 0.64 | 0.93 | 0.82 | 0.88 | 0.91 |
| Adenylate kinase | 0.30 | 0.43 | 0.42 | 0.43 | 0.97 |

The fluctuations of KRAS contacts are close to isotropic. Those of adenylate kinase contacts are not: only 30–43% of the relative motion lies along the contact. In adenylate kinase, Eq. (24) therefore overestimates the distance variance of contacts. Its ranking of contacts still holds. The Spearman coefficient over contacts is 0.64 for the exponential decay model and 0.32 for the GNM. Equation (24) should be used to rank contacts, not to predict absolute variances.

### S4. Inclusion probability and distance variance in four KRAS shells

The largest number of neighbors in KRAS is $k_i = 14$. Six residues reach it. The four with the largest $\sum_j w_{ij}$ are N116, V7, I84 and F78. The same four are selected under both weights.

**Table S9.** Spearman coefficient between the isolated-shell inclusion probability $p_{ij}$ and the MD distance variance of the 14 contacts of each shell. Non-bonded: the 12 contacts with $|i - j| > 1$. With 12 contacts, a coefficient of magnitude 0.58 or more is needed for a two-sided $P < 0.05$.

| **Central residue** | **Exponential, all 14** | **Exponential, non-bonded 12** | **GNM, all 14** | **GNM, non-bonded 12** |
| --- | --- | --- | --- | --- |
| N116 | −0.47 | −0.16 | +0.71 | +0.55 |
| V7 | −0.29 | +0.13 | +0.56 | +0.29 |
| I84 | −0.63 | −0.41 | +0.51 | +0.22 |
| F78 | −0.12 | +0.22 | +0.73 | +0.57 |

The sign depends on the weights. Equation (25) explains why. The variance equals $p_{ij}\, k_B T / (\gamma w_{ij})$. With $w_{ij} = 1$, the variance rises with $p_{ij}$, and the four GNM shells agree. With exponential weights, the variance is proportional to $p_{ij}/w_{ij} = R_{ij}^{(i)}$, not to $p_{ij}$. The test of $R_{ij}^{(i)}$ is Table S6.

Under exponential weights the bonded neighbors have the largest $p_{ij}$, about 0.43. Under the GNM they have the smallest, about 0.17. In both cases they have the smallest MD variance, about 0.001 $Å^2$. Among non-bonded neighbors, $d_{ij}$ ranks the variances better than $p_{ij}$ (Spearman coefficients 0.32–0.61). The GNM coefficients for non-bonded neighbors are positive but not significant ($P = 0.05$–0.48).

In the shell of F78, residue I100 has $p_{ij} = 1$ in both models. I100 touches only F78 inside the shell, so the contact is a bridge of the isolated shell. This is an artifact of isolating the shell.

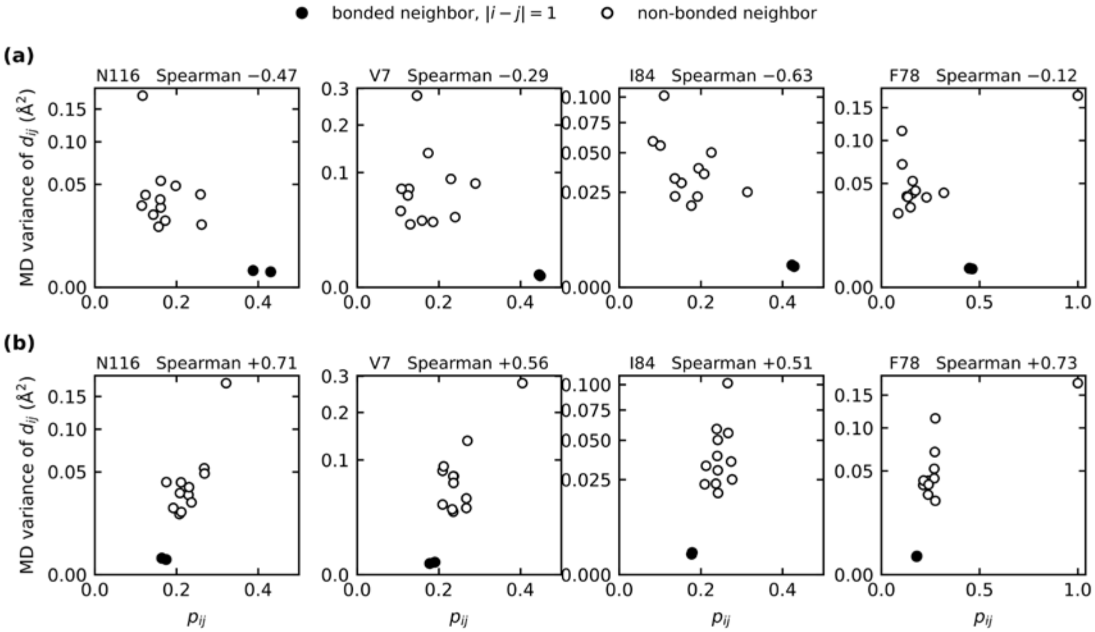


**Figure S1.** MD distance variance of each contact against its isolated-shell inclusion probability $p_{ij}$, for the 14 contacts of the shells of N116, V7, I84 and F78 in KRAS. (a) Exponential decay model, $w_{ij} = \exp(-d_{ij}/\sigma)$ with $\sigma = 1.5$ Å. (b) GNM, $w_{ij} = 1$. Both rows use $r_c = 7.8$ Å and the distances $d_{ij}$ of the reference structure. Filled circles: bonded neighbors, $|i - j| = 1$. Open circles: non-bonded neighbors. The vertical axis has a square-root scale. Its limits are the same in both rows of a column. Each panel gives the Spearman coefficient over all 14 contacts (Table S9). The MD trajectory is 100 ns long (101 frames).

### S5. Distance dependence of the coupling in molecular dynamics

This section bears on the choice of weight in Section 2.1.

#### S5.1 Direct couplings in KRAS

The direct coupling of residues $i$ and $j$ is estimated from the MD covariance matrix $\langle \Delta x_i \cdot \Delta x_j \rangle$. It is the negative of the $(i, j)$ element of the pseudoinverse of this matrix, with the uniform mode removed. It is scaled by the mean value for bonded pairs. In this scale, the GNM gives 1 for every contact. The exponential decay model gives $\exp(-(d_{ij} - 3.8\ \text{Å})/\sigma)$.

**Table S10.** Direct coupling from MD against distance for KRAS pairs with $|i - j| \geq 3$, relative to bonded pairs. Means over 0.5 Å bins with jackknife errors (10 blocks). The last column gives the exponential weight on the same scale at the bin center.

| $d_{ij}$ (Å) | MD | Exponential decay model |
| --- | --- | --- |
| 4.5–5.0 | 0.45 ± 0.09 | 0.53 |
| 5.0–5.5 | 0.37 ± 0.06 | 0.38 |
| 5.5–6.0 | 0.16 ± 0.05 | 0.27 |
| 6.0–6.5 | 0.07 ± 0.06 | 0.20 |
| ≥ 6.5 | 0 within error | ≤ 0.14 |

**Table S11.** Direct coupling from MD for all KRAS pairs with $d_{ij} \leq 7.8$ Å, by sequence separation. Relative to the mean bonded coupling.

| Pairs | Number | $d_{ij}$ (Å) | Mean coupling | Fraction negative |
|---|---|---|---|---|
| $i, i+1$ | 165 | 3.2–3.8 | 1.00 | 0.00 |
| $i, i+2$ | 164 | 4.9–7.3 | −0.20 | 0.70 |
| $i, i+3$ | 82 | 4.8–7.8 | 0.34 | 0.17 |
| $i, i+4$ | 63 | 4.8–7.8 | 0.03 | 0.49 |
| $\lvert i-j \rvert \geq 5$ | 291 | 4.2–7.8 | 0.09 | 0.40 |

The MD coupling is not constant within the cutoff. It falls from about 0.5 at 5 Å to about 0 at 6.5 Å. No class of pairs except the bonded pairs reaches the GNM value of 1. The exponential weight matches MD up to 5.5 Å. Beyond 5.5 Å the MD coupling falls faster. The $i, i+2$ couplings are negative. They express the bending stiffness of the chain. A network of positive springs cannot represent them.

The estimator was tested on synthetic trajectories generated from each model on the same structure (20 repeats). With 101 frames, data from the GNM return 0.96 to 1.03 in every bin, with errors of at most 0.18. Data from the exponential decay model return its own weights. If KRAS followed the GNM, the MD profile would stay near 1 up to 7.5 Å. It gives 0.07 at 6.0–6.5 Å.

Three limitations apply. Only the isotropic $N \times N$ inverse can be computed from 101 frames. The frames are correlated in time, so the effective number of samples is below 101. The coupling between Cα atoms obtained from MD is itself effective. It is the Schur complement of the side chains and the solvent onto the Cα atoms.

### S5.2 Functional form of the weight in adenylate kinase

The same estimator was applied to the 1 μs trajectory of adenylate kinase (1000 frames). For pairs with $|i-j| \geq 7$, the coupling is 4.36 ± 0.17 kcal $mol^{-1}$ $Å^{-2}$ at 4.8 Å and 2.06 ± 0.14 at 5.25 Å. It is about zero from 5.8 to 6.7 Å. It has a second peak, 0.82 ± 0.07, at 7.25 Å. It is zero within noise beyond about 8.3 Å. The two halves of the trajectory agree (binned correlation 0.997).

Four forms were fitted to the binned couplings. The chi-square values (37 degrees of freedom) are 225 for a power law, 233 for an exponential, 235 for a Gaussian and 326 for a constant within a cutoff. Each form was also used to build a model covariance, which was compared with the MD covariance. The relative errors are 0.681 (constant within 7.5 Å), 0.683 (Gaussian), 0.685 (exponential, $\sigma = 1.75$ Å), 0.689 (exponential, $\sigma = 1.5$ Å) and 0.715 (power law with exponent 5).

MD therefore supports a coupling that decays with distance and vanishes beyond about 8 Å. A constant coupling within the cutoff fits the couplings worst. MD does not select the exponential form over a Gaussian or a power law. The covariance alone does not separate the forms.

### S6. B-factors

**Table S12.** Agreement of predicted and crystallographic B-factors. The error is the root-mean-square deviation divided by the mean experimental B-factor. One scale factor per protein. The parameters were chosen by leave-one-out. The Wilcoxon test is paired over proteins.

| Set | GNM | Exponential decay model | Proteins where exponential is better |
| --- | --- | --- | --- |
| 30-protein benchmark | 0.365 ($r_c = 7.3$ Å) | 0.332 (σ = 1.5 Å, no cutoff) | 24 of 30 ($P = 1.8 \times 10^{-5}$) |
| 316 single-chain X-ray structures, resolution ≤ 2.0 Å (holo4k set [S7]) | 0.393 | 0.352 | 274 of 316 |

The exponential decay model lowers the error by 8.9% on the 30 proteins and by 10.5% on the 316 structures. With $\sigma = 1.5$ Å fixed, against the GNM at $r_c = 7.3$ Å, it is better in 289 of the 316 structures. The best single parameters are σ = 1.5 Å without a cutoff and $r_c = 7.3$ Å on the 30 proteins, and $\sigma = 6.7$ Å and $r_c = 12.9$ Å on the 316 structures.

The same benchmark compares the exponential weight with the Gaussian weight $\exp(-(d_{ij}/\sigma_G)^2)$. Without a cutoff, and with one scale per protein, the errors are 0.332 for the exponential (σ = 1.5 Å) and 0.336 for the Gaussian ($\sigma_G = 4.47$ Å). The exponential is better for 22 of the 30 proteins (Wilcoxon test, Bonferroni-corrected $P = 0.004$). With the cutoff of the main text, $r_c = 7.8$ Å, the errors are 0.343 and 0.345. With one scale for all proteins and a static term per protein, no significant difference between the GNM, the exponential and the Gaussian is detected (Bonferroni-corrected $P \geq 0.57$). In that fit the optimal decay length at $r_c = 7.8$ Å is 2.75 Å.

### S7. Inclusion probabilities and minimum-cost paths

This section supports Section 3.2. The cost of a contact is $-\ln p_{ij}$, with $p_{ij}$ from the whole protein. The minimum-cost path between two residues is found by Dijkstra’s algorithm. All pairs of residues with $|i - j| > 1$ are included.

**Table S13.** Inclusion probabilities and minimum-cost paths in the whole protein. Crystal structures as in Section S1.1. Spearman coefficients are over non-bonded contacts. The Jaccard index of two paths is the number of intermediate residues they share, divided by the number in either path.

| | KRAS | Ubiquitin | Lysozyme | CheY |
| --- | --- | --- | --- | --- |
| Spearman($p_{ij}$, $d_{ij}$), GNM | −0.03 | +0.17 | +0.04 | +0.03 |
| Spearman($p_{ij}$, $d_{ij}$), exponential | −0.93 | −0.92 | −0.93 | −0.94 |
| Identical paths | 10% | 13% | 13% | 10% |
| Mean Jaccard index | 0.33 | 0.37 | 0.35 | 0.33 |
| Mean contacts per path: fewest possible | 3.92 | 3.22 | 3.69 | 3.64 |
| Mean contacts per path: GNM | 3.95 | 3.22 | 3.72 | 3.66 |
| Mean contacts per path: exponential | 5.46 | 4.60 | 4.86 | 5.12 |
| GNM path has the fewest contacts | 97.6% | 100% | 97.6% | 98.7% |

Examples of paths:

- KRAS, Y137 to Q61. GNM: 137–139–113–81–11–61, mean contact length 6.64 Å. Exponential: 137–134–113–80–10–11–60–61, mean contact length 4.91 Å.
- CheY, D57 to Y106. GNM: 57–87–106. Exponential: 57–86–106.
- Ubiquitin, K48 to L70. GNM: 48–44–70. Exponential: 48–49–42–70.
- Lysozyme, E35 to D101. GNM: 35–108–107–98–101. Exponential: 35–108–107–103–102–101.

The cost $-\ln p_{ij}$ adds the logarithms of the inclusion probabilities along a path. The inclusion of different contacts in a random spanning tree is not independent. The joint probability is a determinant [S8]. The product of the $p_{ij}$ along a path is therefore not the probability that the path lies in a random spanning tree. The cost is a ranking rule, not a probability.

### S8. Embedding the shell in the protein

#### S8.1 Robustness of Figure 4

Both $R_{ij}$ and $\Delta R_i$ are dimensionless. Multiplied by $k_B T/\gamma$, $\Delta R_i$ is a change in mean-square distance fluctuation, summed over the neighbors, in $Å^2$ (Eq. 24). For the KRAS structure of Figure 4 (MD frame 0), all 166 values of $\Delta R_i$ lie between −199.7 and −3.2. The inequality $R_{ij} \leq R_{ij}^{(i)}$ holds in every frame of the trajectory.

The depth of $\Delta R_i$ follows burial and packing. Its Spearman coefficient with the solvent-accessible surface area of residue $i$ (Shrake–Rupley, all atoms) is +0.58. Its Spearman coefficient with the number of neighbors $k_i$ is −0.61. Per neighbor, $\Delta R_i/k_i$ gives +0.39 and −0.35. In each of the eight deepest residues of frame 0, a single neighbor at 7.5–7.7 Å, just inside the cutoff, gives 73–95% of $\Delta R_i$. Its weight is about $\exp(-7.6/1.5) \approx 0.006$. Over all residues, the largest single neighbor gives a median of 38% of $\Delta R_i$.

Over the 101 frames, the Pearson coefficient between $\Delta R_i$ of frame 0 and its mean over frames is 0.68. The mean frame-to-frame coefficient is 0.64. The eight residues labeled in Figure 4 rank as follows by the MD mean: E143 1, I100 2, T127 3, F78 4, V160 19, Y4 31, I21 72, Y32 158. Y32 and I21 are deep only in frame 0. Their shells contain neighbors near the 7.8 Å cutoff with very small weights.

The eight deepest medians over the trajectory are E143, I100, I24, T127, F78, A130, I46 and G115. Four of them are labeled in Figure 4: E143, I100, T127 and F78.

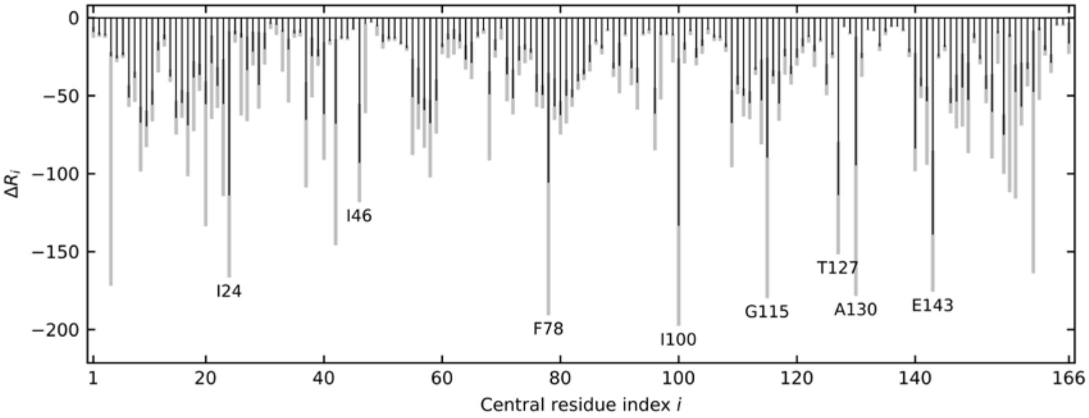


**Figure S2.** $\Delta R_i$ (Eq. 26) against the central residue index $i$ in KRAS, computed in each of the 101 frames of the 100 ns trajectory. Black line: median over frames. Grey line: 10th to 90th percentile. Exponential decay model, $w_{ij} = \exp(-d_{ij}/\sigma)$ with $\sigma = 1.5$ Å and $r_c = 7.8$ Å, in each frame. The eight deepest medians are labeled.

### S8.2 Eliminating a bound ligand: GTP and $Mg^{2+}$ in KRAS

Section 2.6 eliminates the rest of the protein outside a shell. The same reduction can eliminate a bound ligand. Here $X$ is the set of nucleotide nodes. Two partitions were used: 6 group nodes (the γ-, β- and α-phosphates, ribose, base and $Mg^{2+}$) and 33 atom nodes. The weight rule is the same for every pair. The reduction gives the Kirchhoff matrix of the protein with the nucleotide eliminated. The checks of Section 2.6 hold for both partitions: the added weights are non-negative and confined to the interface, and no effective distance increases.

The interface contains 18 residues with group nodes (10–18, 33–35, 57, 59, 117, 145–147) and 32 with atom nodes. The prediction has no fitted parameter. Holding the effective distance without the nucleotide fixed, the mean-square relative displacement of Eq. (23) should fall as the reduction by the nucleotide grows. Table S14 tests it.

**Table S14.** Partial Spearman coefficient between the MD value of $\langle |\Delta x_j - \Delta x_k|^2 \rangle$ and the reduction of $R_{jk}$ caused by eliminating the nucleotide. The effective distance without the nucleotide is held fixed. The prediction is negative. Cross-motif pairs connect different nucleotide-binding motifs.

| Pairs | Group nodes | Atom nodes |
| --- | --- | --- |
| Interface pairs | −0.279 (153 pairs) | −0.381 (496 pairs) |
| Cross-motif pairs | −0.205 (419 pairs) | −0.446 (419 pairs) |
| All pairs | +0.158 (13,695 pairs) | +0.099 (13,695 pairs) |

Near the nucleotide the sign is as predicted. Removing any one residue leaves every interface and cross-motif coefficient negative. Over all pairs the sign is wrong, so the nucleotide term is not supported far from the interface.

The nucleotide term improves the prediction for interface pairs only slightly. Without it, the Spearman coefficient between the MD value and $R_{jk}$ is 0.867 (group nodes) and 0.866 (atom nodes). The best values are 0.891 with the full term (group nodes) and 0.894 with one tenth of it (atom nodes). The equal-weight rule therefore overweights the atom nodes about tenfold. The factor was fitted on the same data.

The largest added weights all involve G15. They connect the P-loop to the SAK motif (145–147), the NKxD motif (117) and switch I (33). Switch II receives no large weight.

### S9. Sensitivity of the contact classification to $\rho^*$

Section 2.5 classifies a contact as covalent-like when $\rho_{ij} < \rho^*$ and as steric otherwise, with $\rho^* = 5$ (Eq. 14). Table S15 repeats the classification for $\rho^* = 3$, 4, 5, 6 and 8. These values correspond to $p^* = 1/4$, 1/5, 1/6, 1/7 and 1/9. The calculation uses the isolated shell, as Figure 5 does. Each central residue $i$ and each neighbor $j$ give one entry. A contact therefore enters twice, once in the shell of each of its residues. KRAS (kras.pdb, residues 1–166) gives 1482 entries. Ubiquitin (residues 1–76) gives 634.

**Table S15.** Contact classification at five values of $\rho^*$. Isolated shell, $r_c = 7.8$ Å. Exponential: $w_{ij} = \exp(-d_{ij}/\sigma)$ with $\sigma = 1.5$ Å. GNM: $w_{ij} = 1$. Non-bonded: $|i - j| > 1$. The boundary bin is the first 0.5 Å bin, counted from 4 Å, in which fewer than half of the non-bonded contacts are covalent-like. A dash marks an empty class.

| **Protein, weight** | **Quantity** | $\rho^* = 3$ | $\rho^* = 4$ | $\rho^* = 5$ | $\rho^* = 6$ | $\rho^* = 8$ |
|---|---|---|---|---|---|---|
| KRAS, exponential | Covalent-like, all contacts | 41% | 55% | 70% | 80% | 91% |
| | Covalent-like, chain neighbors | 100% | 100% | 100% | 100% | 100% |
| | Median $d_{ij}$, covalent-like, non-bonded (Å) | 5.2 | 5.5 | 5.7 | 5.8 | 6.0 |
| | Median $d_{ij}$, steric, non-bonded (Å) | 6.3 | 6.5 | 6.8 | 7.0 | 7.2 |
| | Changed class relative to $\rho^* = 5$ | 29% | 15% | — | 10% | 21% |
| | Boundary bin, non-bonded (Å) | 5.0–5.5 | 5.5–6.0 | 6.5–7.0 | 6.5–7.0 | 7.5–7.8 |
| KRAS, GNM | Covalent-like, all contacts | 69% | 94% | >99% | 100% | 100% |
| | Covalent-like, chain neighbors | 51% | 78% | >99% | 100% | 100% |
| | Median $d_{ij}$, covalent-like, non-bonded (Å) | 6.3 | 6.2 | 6.2 | 6.2 | 6.2 |
| | Median $d_{ij}$, steric, non-bonded (Å) | 5.8 | 5.0 | — | — | — |
| | Changed class relative to $\rho^* = 5$ | 31% | 5% | — | 0% | 0% |
| Ubiquitin, exponential | Covalent-like, all contacts | 39% | 53% | 68% | 79% | 94% |
| | Covalent-like, chain neighbors | 100% | 100% | 100% | 100% | 100% |
| | Median $d_{ij}$, covalent-like, non-bonded (Å) | 5.0 | 5.4 | 5.6 | 5.7 | 6.0 |
| | Median $d_{ij}$, steric, non-bonded (Å) | 6.3 | 6.5 | 6.6 | 6.7 | 7.3 |
| | Changed class relative to $\rho^* = 5$ | 29% | 15% | — | 11% | 27% |
| | Boundary bin, non-bonded (Å) | 5.0–5.5 | 5.5–6.0 | 6.0–6.5 | 6.5–7.0 | 7.5–7.8 |
| Ubiquitin, GNM | Covalent-like, all contacts | 74% | 96% | 100% | 100% | 100% |
| | Covalent-like, chain neighbors | 61% | 84% | 100% | 100% | 100% |

| **Protein, weight** | **Quantity** | $\rho^* = 3$ | $\rho^* = 4$ | $\rho^* = 5$ | $\rho^* = 6$ | $\rho^* = 8$ |
|---|---|---|---|---|---|---|
| | Median $d_{ij}$, covalent-like, non-bonded (Å) | 6.3 | 6.1 | 6.1 | 6.1 | 6.1 |
| | Median $d_{ij}$, steric, non-bonded (Å) | 5.6 | 5.8 | — | — | — |
| | Changed class relative to $\rho^* = 5$ | 26% | 4% | — | 0% | 0% |

With exponential weights, the fraction of covalent-like contacts depends strongly on $\rho^*$. It rises from 41% at $\rho^* = 3$ to 91% at $\rho^* = 8$ in KRAS, and from 39% to 94% in ubiquitin. Relative to $\rho^* = 5$, 10–29% of the entries change class. The boundary between the two classes moves from 5.0–5.5 Å to 7.5–7.8 Å.

Two results hold at every $\rho^*$. The chain neighbors are covalent-like. The median covalent-like non-bonded contact is 1.0–1.3 Å shorter than the median steric one.

With uniform weights, $\rho_{ij}$ never exceeds 5.1 in KRAS and 5.0 in ubiquitin. At $\rho^* \geq 5$ almost every contact is therefore covalent-like, and the classification does not separate the contacts. At $\rho^* = 3$ and 4, the steric contacts are the shorter ones. At $\rho^* = 3$, 39–49% of the chain neighbors are steric.

### S10. Derivations

#### S10.1 Foster’s identity (Eq. 8)

The Kirchhoff matrix of the shell is a sum over its contacts:

$$\Gamma^{(i)} = \sum_{e \in E_i} w_e \, \mathbf{b}_e \mathbf{b}_e^{\mathsf{T}} \tag{S2}$$

Equation (7) gives $p_e = w_e \, \mathbf{b}_e^{\mathsf{T}} \Gamma^{(i)+} \mathbf{b}_e$. The sum over contacts is a trace:

$$\sum_{e \in E_i} p_e = \mathrm{Tr}\left( \Gamma^{(i)+} \sum_{e \in E_i} w_e \, \mathbf{b}_e \mathbf{b}_e^{\mathsf{T}} \right) = \mathrm{Tr}\left( \Gamma^{(i)+} \Gamma^{(i)} \right) = n_i - 1 \tag{S3}$$

The product $\Gamma^{(i)+} \Gamma^{(i)}$ projects onto the vectors orthogonal to the uniform vector. When the shell is connected, this space has dimension $n_i - 1$. The steric shares therefore sum to $m_i - (n_i - 1) = \beta_i$.

#### S10.2 Removal of one contact (Eqs. 9 and 11)

Removing contact $e = (j, k)$ gives $\Gamma_{\backslash e}^{(i)} = \Gamma^{(i)} - w_{jk} \mathbf{b}_{jk} \mathbf{b}_{jk}^{\mathsf{T}}$. On the vectors orthogonal to the uniform vector, $\Gamma^{(i)}$ is invertible with inverse $\Gamma^{(i)+}$. The matrix determinant lemma then gives

$$\mathrm{det}^* \Gamma_{\backslash e}^{(i)} = \mathrm{det}^* \Gamma^{(i)} \left( 1 - w_{jk} \mathbf{b}_{jk}^{\mathsf{T}} \Gamma^{(i)+} \mathbf{b}_{jk} \right) = \mathrm{det}^* \Gamma^{(i)} \left( 1 - p_{jk} \right) \tag{S4}$$

By Eq. (6), $\mathrm{det}^* \Gamma^{(i)} = n_i Z_i$. Equation (9) follows. When $p_{jk} = 1$, the contact is a bridge. Its removal disconnects the shell. Then $Z_{i,\backslash e} = 0$, and Eq. (9) holds directly. Equation (S4) holds only for $p_{jk} < 1$: $\det^*$, the product of the non-zero eigenvalues, is not zero for a disconnected shell.

The shell has the potential energy of Eq. (20), restricted to its residues. Its configurational integral over the $3(n_i - 1)$ internal coordinates is Gaussian:

$$Q_i \propto \left(\frac{2\pi k_B T}{\gamma}\right)^{3(n_i-1)/2} \left(\det{}^*\Gamma^{(i)}\right)^{-3/2} \tag{S5}$$

The factor 3 counts the three Cartesian components. At fixed $T$ and $\gamma$, the entropy changes only through $\det^*\Gamma^{(i)}$. Equation (S4) then gives Eq. (11):

$$\Delta S_{\backslash e}^{(i)} = -\frac{3}{2} k_B \ln \frac{\det^*\Gamma_{\backslash e}^{(i)}}{\det^*\Gamma^{(i)}} = -\frac{3}{2} k_B \ln\left(1 - p_{jk}\right) \tag{S6}$$

#### S10.3 Determinant of the reduced matrix (Eq. 19)

Let $v$ be a residue of $\bar{S}_i$. Delete the row and column of $v$ from $\Gamma$ and from $\Gamma_{\text{eff}}^{(i)}$. Denote the results by the subscript $(v)$. The block-determinant formula gives

$$\det\Gamma_{(v)} = \det\Gamma_{XX} \det\left(\Gamma_{\text{eff}}^{(i)}\right)_{(v)} \tag{S7}$$

The Matrix-Tree Theorem gives $\det^*\Gamma = N\det\Gamma_{(v)}$ and $\det^*\Gamma_{\text{eff}}^{(i)} = n_i \det\left(\Gamma_{\text{eff}}^{(i)}\right)_{(v)}$. Therefore

$$\det{}^*\Gamma = \frac{N}{n_i} \det\Gamma_{XX} \det{}^*\Gamma_{\text{eff}}^{(i)} \tag{S8}$$

This is Eq. (19). A three-residue chain a–b–c checks the factor $N/n_i$. Keep a and b. Then $\det^*\Gamma = 3$, $\det\Gamma_{XX} = 1$ and $\det^*\Gamma_{\text{eff}}^{(i)} = 2$. The factor $N/n_i = 3/2$ restores the equality. In terms of spanning-tree partition functions, Eq. (S8) reads $Z = \det\Gamma_{XX} Z_{\text{eff}}$. Here $Z$ and $Z_{\text{eff}}$ are the weighted spanning-tree sums of the protein and of the reduced shell. The logarithm of Eq. (S8) shows what the isolated shell omits: $\ln\det\Gamma_{XX}$ and the constant $\ln(N/n_i)$. The isolated shell omits, in addition, the environment term $\Delta\Gamma_{\text{env}}^{(i)}$ of Eq. (18).

#### S10.4 Distance variance (Eqs. 23 and 24)

Equation (21) gives the second moments of the displacements. The mean-square relative displacement of $j$ and $k$ is

$$\left\langle \left|\Delta x_j - \Delta x_k\right|^2 \right\rangle = \frac{3k_B T}{\gamma}\left(\Gamma_{jj}^+ + \Gamma_{kk}^+ - 2\Gamma_{jk}^+\right) = \frac{3k_B T}{\gamma} R_{jk} \tag{S9}$$

The GNM fluctuations are isotropic. Each Cartesian component carries one third of Eq. (S9). To first order, $\Delta d_{jk}$ is the component of $\Delta x_k - \Delta x_j$ along the line from $j$ to $k$. Equation (24) follows. Section S3.3 tests the isotropy in MD.

### S11. Sensitivity to the weight function, $\sigma$ and $r_c$

This section supports Sections 2.1 and 3.1. Table S16 repeats the comparison of Table 2 with other weight functions and other values of $\sigma$ and $r_c$. The pairs are always those of Table 2, the contacts with $d_{ij} \leq 7.8$ Å in the reference structure. Only the model changes. The weights are the GNM, $w_{ij} = 1$; the exponential, $w_{ij} = \exp(-d_{ij}/\sigma)$; the Gaussian, $w_{ij} = \exp(-(d_{ij}/\sigma_G)^2)$; and the power law, $w_{ij} = d_{ij}^{-q}$. Every weight is zero beyond $r_c$. Without a cutoff, $\sigma_G = 4.47$ Å gives the lowest B-factor error of the Gaussian on the 30-protein benchmark, as $\sigma = 1.5$ Å does for the exponential (Section S6). The trajectories are those of Table S1.

**Table S16.** Pearson coefficient between model and MD values of $C_{ij}$ for other weight functions and parameters. Pairs as in Table 2. Values are KRAS / ubiquitin / lysozyme. $r_c = 7.8$ Å unless stated.

| Weight | Parameter | All pairs: KRAS / ubiquitin / lysozyme | Non-bonded pairs: KRAS / ubiquitin / lysozyme |
| --- | --- | --- | --- |
| GNM | $r_c = 7.0$ Å | 0.60 / 0.49 / 0.56 | 0.58 / 0.44 / 0.55 |
| GNM | $r_c = 7.3$ Å | 0.59 / 0.47 / 0.51 | 0.56 / 0.42 / 0.50 |
| GNM | $r_c = 7.8$ Å (Table 2) | 0.50 / 0.38 / 0.35 | 0.46 / 0.30 / 0.32 |
| GNM | $r_c = 8.5$ Å | 0.45 / 0.31 / 0.26 | 0.41 / 0.21 / 0.21 |
| GNM | $r_c = 10$ Å | 0.40 / 0.24 / 0.18 | 0.38 / 0.15 / 0.13 |
| Exponential | $\sigma = 1.5$ Å, $r_c = 7.0$ Å | 0.71 / 0.63 / 0.68 | 0.63 / 0.48 / 0.60 |
| Exponential | $\sigma = 1.5$ Å, $r_c = 7.3$ Å | 0.71 / 0.62 / 0.68 | 0.62 / 0.47 / 0.60 |
| Exponential | $\sigma = 1.5$ Å, $r_c = 7.8$ Å (Table 2) | 0.70 / 0.62 / 0.67 | 0.61 / 0.45 / 0.58 |
| Exponential | $\sigma = 1.5$ Å, $r_c = 8.5$ Å | 0.70 / 0.61 / 0.67 | 0.60 / 0.44 / 0.57 |
| Exponential | $\sigma = 1.5$ Å, $r_c = 10$ Å | 0.70 / 0.61 / 0.67 | 0.60 / 0.43 / 0.55 |
| Exponential | $\sigma = 1.0$ Å | 0.73 / 0.64 / 0.71 | 0.63 / 0.46 / 0.61 |
| Exponential | $\sigma = 2.0$ Å | 0.68 / 0.59 / 0.64 | 0.59 / 0.44 / 0.55 |
| Exponential | $\sigma = 3.0$ Å | 0.64 / 0.55 / 0.58 | 0.56 / 0.41 / 0.50 |
| Exponential | $\sigma = 5.0$ Å | 0.59 / 0.51 / 0.51 | 0.53 / 0.38 / 0.44 |
| Gaussian | $\sigma_G = 3.16$ Å | 0.72 / 0.64 / 0.70 | 0.63 / 0.47 / 0.62 |
| Gaussian | $\sigma_G = 4.47$ Å (B-factor optimum) | 0.68 / 0.60 / 0.65 | 0.60 / 0.45 / 0.56 |
| Gaussian | $\sigma_G = 6.32$ Å | 0.62 / 0.53 / 0.56 | 0.55 / 0.41 / 0.49 |
| Power law | $q = 2$ | 0.65 / 0.57 / 0.60 | 0.57 / 0.41 / 0.50 |
| Power law | $q = 4$ | 0.72 / 0.63 / 0.69 | 0.62 / 0.45 / 0.58 |
| Power law | $q = 6$ | 0.73 / 0.65 / 0.72 | 0.62 / 0.45 / 0.62 |
| Distance alone | $-d_{ij}$ | 0.68 / 0.71 / 0.72 | 0.47 / 0.49 / 0.52 |

At $r_c = 7.8$ Å, every decaying weight gives higher coefficients than the GNM in every protein. The exponential decay model hardly depends on the cutoff. From $r_c = 7.0$ to 10 Å its coefficient over all pairs changes by at most 0.02, and over the non-bonded pairs by at most 0.05. The GNM coefficient falls with $r_c$, by 0.20–0.38 over all pairs. A contact added beyond 7.0 Å has a weight below 0.01 in the exponential decay model and a weight of 1 in the GNM.

The coefficients rise as the decay becomes steeper. Over all pairs, they are 0.64–0.73 at $\sigma = 1.0$ Å and 0.51–0.59 at $\sigma = 5.0$ Å. The value $\sigma = 1.5$ Å was fixed by the B-factors, not by MD. With its parameter fixed in the same way, the Gaussian gives coefficients 0–0.02 lower than the exponential. Power laws with $q = 4$ and $q = 6$ give coefficients equal to or up to 0.05 higher than the exponential.

The correlations $C_{ij}$ therefore do not select the exponential form. They select a weight that decays steeply inside the first coordination shell. The MD couplings of Section S5 lead to the same conclusion. The exponential form rests on Postulate 3 (Section 2.1). The B-factors separate the two forms only weakly (Section S6).

### S12. Code and data

The calculations used Python with NumPy, SciPy, MDAnalysis and mdtraj. The scripts are:

- Section S2 and Table 2: table2_correlations.py, which also gives Tables S2, S3 and S5; Figure 1: figure1_cij_histograms.py; Figures 2 and 5: figure2_shell_p.py, figure5_rho.py; functions shared by all scripts: gnm_core.py, figstyle.py.
- Tables S4 and S5, and the checks of Table 2 and Figure 1: Manuscript15_SI_section31_checks.py.
- Section S3.2: MD.py, GNM.py. Section S3.3: var_shell.py, kras_shell.py.
- Section S4: figure_s1_variance.py, which also gives Table S9.
- Section S5: calc.py, jack.py, synth.py, fcs.py, cov_shell.py.
- Section S6: gnm_bfactor.py (30 proteins), gnm_td30.py (316 structures).
- Section S7 and Figure 3: figure3_paths.py.
- Figures S1 and S2 as printed here, with their data files: figure_s1_variance.py and figure4_delta_r.py.
- Section S8 and Figure 4: figure4_delta_r.py (also Figure S2), figure4_kras_md.py, kras_gtp_partner.py.
- Section S9 and Table S15: table_s15_rhostar.py.
- Section S11 and Table S16: table_s16_sensitivity.py.

The scripts and the processed data are available at github.com/fatmasenguler and on Zenodo (doi:10.5281/zenodo.24718095). The trajectories are available from their sources (Table S1).

### Supplementary references


[S1] Roet S, Swenson D and Vreede J 2020 Hundred nanosecond molecular dynamics simulation of the G domain of K-Ras4B [dataset] *figshare* doi:10.6084/m9.figshare.13135976.v1

[S2] Aina A, Hsueh S C C and Plotkin S S 2023 Molecular dynamics-generated ensemble dataset of ubiquitin [dataset] *Zenodo* doi:10.5281/zenodo.7792288

[S3] Aina A, Hsueh S C C and Plotkin S S 2023 PROTHON: a local order parameter-based method for efficient comparison of protein ensembles *Journal of Chemical Information and Modeling* **63** 3453–61

[S4] Lemkul J A 2018 From proteins to perturbed Hamiltonians: a suite of tutorials for the GROMACS-2018 molecular simulation package *Living Journal of Computational Molecular Science* **1** 5068

[S5] MDSubSampler test data, github.com/alepandini/MDSubSampler (files MD_4AKEA_protein.xtc and .gro)

[S6] Wilson D B 1996 Generating random spanning trees more quickly than the cover time *Proceedings of the 28th Annual ACM Symposium on Theory of Computing* 296–303

[S7] Krivák R and Hoksza D 2018 P2Rank: machine learning based tool for rapid and accurate prediction of ligand binding sites from protein structure *Journal of Cheminformatics* **10** 39

[S8] Burton R and Pemantle R 1993 Local characteristics, entropy and limit theorems for spanning trees and domino tilings via transfer-impedances *Annals of Probability* **21** 1329–71

[S9] open-collection repository, github.com/miroi/open-collection, directory theoretical_chemistry/software/gromacs-ase/runs/Lysozyme_Tutorial (files md_0_10_noPBC.xtc and equilibration/part_2/npt.gro)
